# Mutant-Selective Covalent Targeting of Oncogenic K-Ras(Q61H)

**DOI:** 10.64898/2026.12.06.771698

**Authors:** Julius Pampel, Alexa Rane Batingana, Qinheng Zheng, Johannes Morstein, Jeevitha D’Souza, Tianfang Shen, Benjamin J. Huang, Kevan M. Shokat

## Abstract

Mutations in *RAS* proto-oncogenes are the most common oncogenic mutations in cancer. The recent FDA approval of the small-molecule drugs sotorasib and adagrasib targeting K-Ras(G12C) highlights the therapeutic potential of mutation-selective, covalent inhibition of Ras oncoproteins. Existing covalent inhibitors are currently limited to Ras G12 and G13 hotspot mutants. Here, we report the discovery of novel Switch-II pocket (S-IIP) ligands that covalently target the Ras mutants K-Ras(Q61C/R/K/H). We first demonstrate that Ras(Q61X) oncoproteins are druggable using a chemical genetic strategy with K-Ras(Q61C) serving as a proof-of-concept for the covalent targeting at the 61 position. Next, we extend this strategy to the commonly occurring K-Ras(Q61R/K/H) proteins *in vitro* and demonstrate the inhibition of cellular K-Ras(Q61H) signaling in cancer cells. Our findings expand the covalent chemistry toolbox and serve as a basis for mutation-specific therapy of Ras(Q61X) driven cancers.

## Introduction

Activating mutations in the three *RAS* isoforms, *KRAS*, *HRAS,* and *NRAS,* are the most common oncogenic alterations in human cancer, occurring in approximately 20% of all cancer cases.^1,2^ Nearly all mutations cluster at the hotspots G12, G13, and Q61, which impair GTP hydrolysis and thereby activate Ras. Although all hotspot mutations promote Ras signaling, the tissue environment and expression levels influence their distribution across the individual isoforms.^1,3^ Generally, while K-Ras is most frequently (>90%) mutated at G12, N-Ras is mutated predominantly at Q61.^3^ Specifically, N-Ras(Q61R) and N-Ras(Q61K) are common drivers in melanoma, hematologic cancers, and thyroid cancer, while K-Ras(Q61H) occurs most frequently in colorectal, pancreatic, and lung cancer.^1,3–5^

Despite the prevalence of Ras mutations in cancer, therapies that directly target oncogenic Ras were elusive until the recent FDA approval of sotorasib^6,7^ and adagrasib^8^ for the treatment of K-Ras(G12C)-driven non–small cell lung cancer (NSCLC).^9,10^ These clinically approved inhibitors block the activation of GDP-bound K-Ras(G12C) by forming a covalent bond with Cys12, occupying the S-IIP of the protein. Since GTP-bound K-Ras(G12C) retains intrinsic GTPase activity, the protein slowly cycles into the inactive, GDP-bound state, where the approved inhibitors trap it.^11,12^ Similar S-IIP inhibitors have recently been used to design PROTACs for the targeted degradation of K-Ras(G12C)^13^, or pan-K-Ras-degradation^14,15^ of common K-Ras alleles such as G12C, G12D, G13D, and Q61H, but with lower potency against the highly GTP-loaded G12R, Q61R, and Q61K. Another innovative strategy developed by Revolution Medicines to directly target Ras utilizes natural product-inspired molecular glues that form a ternary complex with the active state of Ras and cyclophilin A.^16^ Despite the promising activity of such pan-Ras tricomplex inhibitors against all Ras mutants, including resistance mutants of sotorasib^17^, they have a similar potency against cell lines with wild-type *RAS,* presenting a potential limitation with respect to therapeutic index.^18^ Thus, these pan-Ras tricomplex inhibitors induce some dose-limiting skin and gastrointestinal (GI) toxicities^19^, similar to those observed with MEK kinase inhibitor therapies^20^.

By contrast, the FDA-approved K-Ras(G12C) inhibitors gain a high selectivity over wild-type Ras by directly reacting with the mutant Cys12. Consequently, mutant-selective, covalent approaches will likely continue to play a critical role in targeting Ras-dependent cancers. While covalent, mutant-selective inhibitors have been reported for other K-Ras G12 and G13 mutants, such as G12S^21^, G12R^22^, G12D^23–25^, and G13C^26,27^, no covalent inhibitors have been reported for Q61 mutants.^28^ We therefore set out to develop covalent, S-IIP inhibitors for K-Ras(Q61R), K-Ras(Q61K), and K-Ras(Q61H) oncoproteins. Two main challenges were apparent: 1) the limited chemistry to covalently target arginine, lysine, and histidine, and 2) the fact that Ras(Q61X) oncoproteins are heavily biased in the GTP-bound state, which may render S-IIP pocket inhibitors less potent.^29^

While the FDA-approved inhibitors targeting K-Ras(G12C) rely on robust cysteine-targeting acrylamide warhead chemistry, the covalent targeting of the weaker arginine, lysine, and histidine side chain nucleophiles remains far less developed.^30^ There are limited examples reported for the covalent targeting of arginine, which utilize 1,2-dicarbonyl compounds such as α,β-diketoamide^22^ or phenylglyoxal^31^. However, challenges remain with cellular activity and potential toxicity with these current warheads. For covalently engaging lysine residues, sulfonyl fluorides,^32–35^ fluorosulfates^34,36,37^, and aromatic aldehydes^38–40^, have been successfully utilized, yet the covalent modification of surface-exposed lysine residues remains challenging.^41–43^ Lastly, histidine residues have been covalently modified via α-cyanoenone^44^, thiophosphorodichloridate^45^, epoxide^46,47^, aryl sulfonyl fluorides^35,48,49^, and fluorosulfates^48–52^, but these electrophiles are often ineffective in cells presumably due to their high intrinsic reactivity, and no general strategy for the targeting of histidine has emerged.^53^ Consequently, there remains a need to expand the covalent chemistry toolbox beyond cysteine, focusing on the development of stable, selective, and cell-active warheads.

Apart from the lack of a readily targeted nucleophile, Ras(Q61X) oncoproteins predominantly exist in the GTP-bound state, which may render S-IIP inhibitors ineffective in cells.^29^ While Ras G12 and G13 mutations block the catalytically active interaction with GAPs by introducing steric hindrance, Q61 mutations eliminate the glutamine residue that coordinates the nucleophilic water molecule involved in GTP hydrolysis for both intrinsic and GAP mediated hydrolysis.^54^ Consequently, Ras Q61 mutants are heavily biased in the GTP-bound active state, whereas G12X mutants retain low intrinsic GTPase activity and thus remain susceptible to GDP-state preferring S-IIP inhibitors.^3,29^ This raised the question of whether S-IIP pocket ligands, that preferentially bind the inactive state of Ras,^29^ could effectively inhibit Ras(Q61X) mutants in cells. To establish a proof-of-concept for Ras(Q61X) targeting and initially circumvent the challenges of covalently targeting arginine, lysine, and histidine, we utilized an artificial K-Ras(Q61C) protein that can be targeted via cysteine-targeting acrylamide chemistry. Since mutations of Q61 result in a loss of function, we hypothesized that this Q61C mutant would mimic the biochemical properties of naturally occurring Q61 mutants and their highly biased GTP-loading in cells. The H-Ras(Q61C) allele has previously been characterized as a strongly transforming mutant of NIH 3T3 cells, comparable to H-Ras(Q61R).^55^

In this work, we first utilized a chemical genetic strategy to develop covalent inhibitors of K-Ras(Q61C), providing proof-of-concept that the predominantly GTP-bound Q61 mutants can be targeted via covalent S-IIP inhibitors. These results enabled the subsequent identification of covalent inhibitors targeting K-Ras(Q61R) with a phenylglyoxal and K-Ras(Q61K/H) with sulfonyl fluoride and vinyl sulfone warheads. Together, these mutations account for 76% of K-Ras(Q61X) mutations in human cancer.^3^ Finally, we identified a fluorosulfate-based covalent inhibitor of K-Ras(Q61H), which demonstrates nanomolecular potency in cancer cells. K-Ras(Q61H) is the most common position 61 substitution in K-Ras and accounts for an estimated ten thousand new cancer patients each year in the US.^4^

## Results

### Chemical Genetic Targeting of K-Ras(Q61C)

The current reversible S-IIP ligands were developed to target G12X mutants. Covalent K-Ras G12C ligands possess an acrylamide oriented toward G12C to enable the nucleophilic addition. The high-affinity, non-covalent ligand MRTX1133 engages K-Ras(G12D) with a bicyclic piperazine, forming a salt bridge with the mutant D12 side chain of K-Ras(G12D) in both nucleotide states^56,57^. In order to repurpose these existing S-IIP inhibitors to target somatic mutants at position 61 located on the Switch-II loop rather than the Cys12 mutant on the P-loop required an exploration of new vectors to correctly orient electrophiles toward residue 61 (Fig. 1a, PDB: 7RPZ^56^). We hypothesized that the bicyclic piperazine of MRTX1133 could be derivatized with a variety of linkers to project an acrylamide toward the side chain of the Q61C mutant. We assessed the covalent modification of 1 µM of K-Ras(Q61C) with 50 µM of an in-house acrylamide functionalized MRTX1133 collection (Extended Data Fig. 1a) — which we recently reported to target the mutant cysteine of K-Ras(G13C) — via intact protein mass spectrometry (MS) (Extended Data Fig. 1b,c).^27^ We identified compound **1** (Fig. 1b) as a potent modifier of K-Ras(Q61C)•GDP (Fig. 1c; mass spectrum: Extended Data Fig. 1d), which contains an α-fluorine-substituted acrylamide that confers enhanced GSH stability.^8,42,58^

**Fig. 1:**
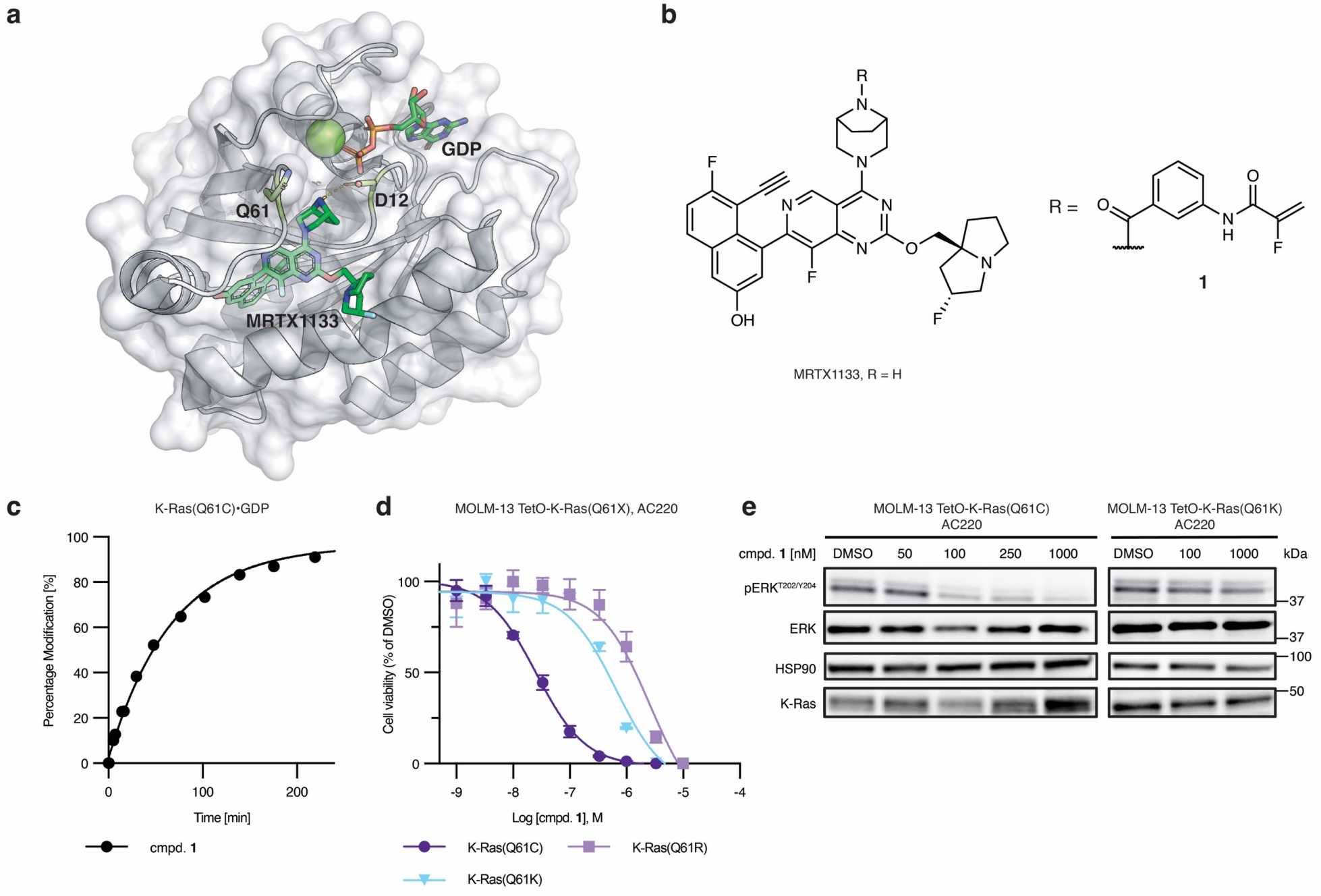
**Chemical genetics targeting of K-Ras(Q61C). a**, Co-crystal structure of MRTX1133 bound to K-Ras(G12D)•GDP (7RPZ). **b**, Chemical structure of 2-fluoro-acrylamide cmpd. **1**. **c**, Kinetics of K-Ras(Q61C) (1 µM) labeling with cmpd. **1** (50 µM) at pH 7.4. Data are representative of two independent experiments. **d**, Relative growth of isogenic MOLM-13 cells expressing K-Ras(Q61C), K-Ras(Q61R) or K-Ras(Q61K) after 72 h treatment with AC220 and cmpd. **1**. Data are presented as mean ± s.d. (n = 3) and are representative of two independent experiments. **e**, Immunoblot of MOLM-13 expressing K-Ras(Q61C) or K-Ras(Q61K) treated with AC220 and either DMSO or cmpd. **1** for 6 h. Data are representative of two independent experiments.

To assess whether **1** can engage the artificial K-Ras(Q61C) protein in cells, we generated switchable FLT3-mutant MOLM-13 cell lines expressing individual mCherry-K-Ras(Q61X) mutants (X = C, K, H, R), thereby mimicking secondary KRAS resistance mutations in response to FLT3 therapy.^59,60^ The addition of the FLT3 inhibitor quizartinib and doxycycline simultaneously inactivates oncogenic FLT3 and induces the expression of the respective Ras(Q61X) mutants, resulting in Ras(Q61X) dependent cell survival^59,60^. MOLM-13 cells expressing either K-Ras(Q61C), K-Ras(Q61R), or K-Ras(Q61K) were then incubated with quizartinib, doxycycline and compound **1** for 72 h, after which the cell viability was assessed. Since acrylamides are very selective towards cysteine thiols,^61^ we would expect compound **1** to be inactive in cells expressing the K-Ras(Q61R) or K-Ras(Q61K) mutants. Indeed, compound **1** induced a dose-dependent mutant-selective decrease in cell growth in cell lines expressing K-Ras(Q61C) with an IC50 of 26 nM and high selectivity over both K-Ras(Q61K) (IC50: 656 nM) and K-Ras(Q61R) cells (IC50: 2.6 µM) (Fig. 1d; for characterization of analogs see Extended Data Fig. 2a,b). Treatment with compound **1** further led to a dose-dependent reduction of downstream phosphorylated ERK (phospho-ERK) in MOLM-13 cells expressing K-Ras(Q61C) but not in isogenic K-Ras(Q61K) expressing cells (Fig. 1e, for characterization of analogs see Extended Data Fig. 2c). From this, we concluded that therapeutic targeting of the naturally occurring Q61X mutants is possible via a covalent chemistry approach through the S-IIP, despite the high GTP-loaded state of Q61 mutants.

### Covalent targeting of K-Ras(Q61R) with a phenylglyoxal electrophile

Based on our previous study that leveraged an α,β-diketoamide to target the mutant R12 of K-Ras(G12R),^22^ we hypothesized that a mechanistically similar phenylglyoxal warhead^31^ would covalently modify the R61 residue in K-Ras(Q61R). We synthesized compound **2** by linking 4-(2,2-dihydroxyacetyl)benzoic to the piperazine moiety of MRTX1133 via an amide coupling (Fig. 2a). We then incubated 50 µM of **2** with 1 µM of recombinant K-Ras(Q61R) protein and assessed the formation of the covalent imidazoline product (Fig. 2b) via intact protein mass spectrometry. However, compound **2** showed only minimal activity, modifying only ∼5% of the protein after 30 minutes (Fig. 2c). We hypothesized that the para-phenylglyoxal warhead might be pointing away from the R61 side chain and be in an unfavorable orientation for the covalent reaction. Consequently, we reasoned that using an alternative diamine to link the phenylglyoxal to the quinazoline core of MRTX1133 could increase flexibility and better orient the warhead towards R61 side chain. To this end, the piperazine moiety of MRTX1133 was replaced with a series of diverse diamines and linked to 4-(2,2-dihydroxyacetyl)benzoic acid via amide coupling (Fig. 2a).

**Fig. 2:**
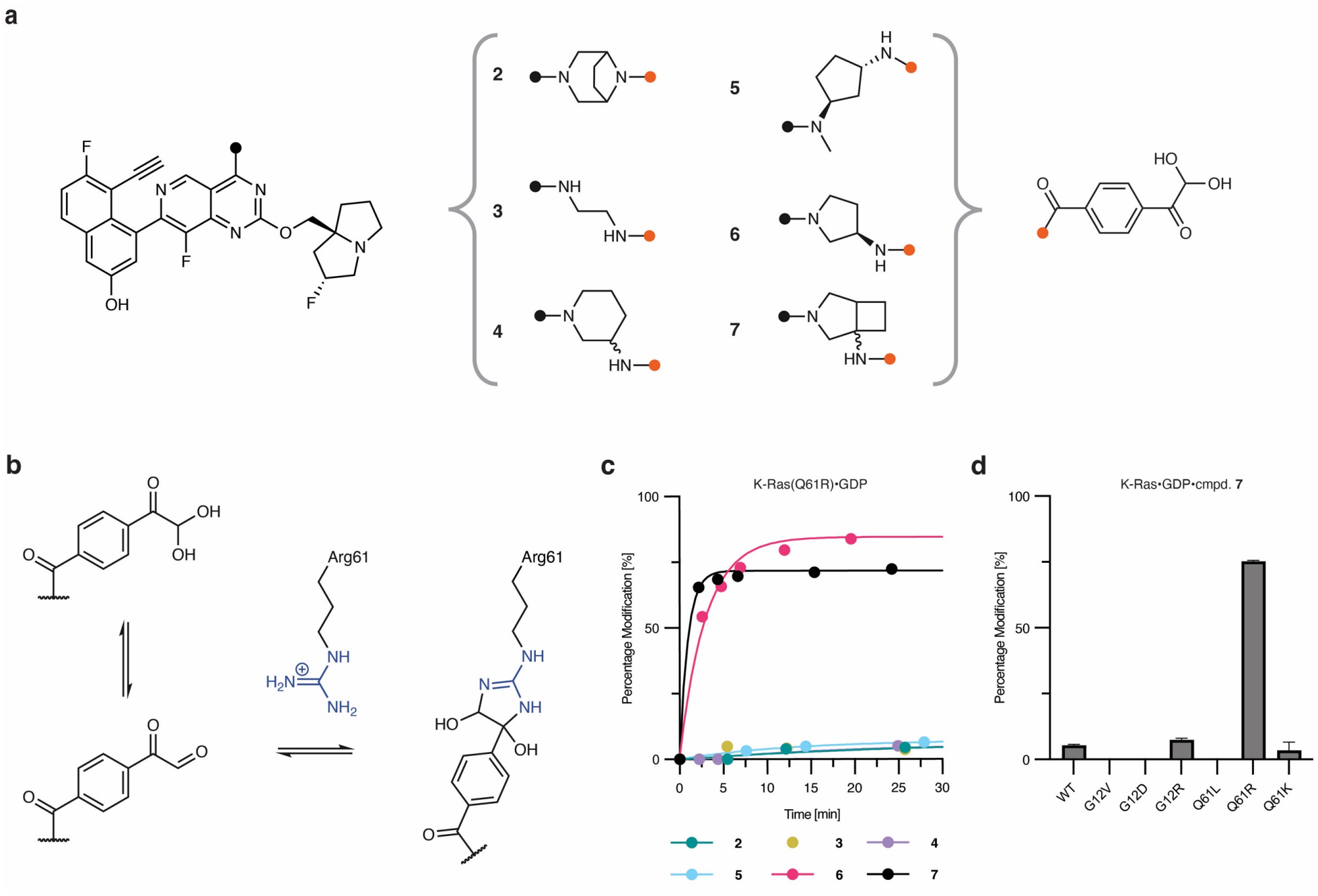
Covalent targeting of K-Ras(Q61R) with a phenylglyoxal electrophile. **a**, Chemical structures of the diamine phenylglyoxal SAR series. **b**, Reaction scheme between phenylglyoxal and arginine. **c**, Kinetics of K-Ras(Q61R)•GDP (1 µM) labeling with compounds from panel **a** (50 µM) at pH 8.0. Data are representative of two independent experiments. **d**, Covalent modification of K-Ras•GDP mutants (1 µM) by cmpd. **7** (50 µM, 30 min, pH 8). Data are presented as mean ± s.d. (n = 3).

However, compounds based on ethylenediamine (cmpd. **3**), piperidin-3-ylamine (cmpd. **4**), or cyclopentane-1,3-diamine (cmpd. **5**) did not significantly modify recombinant K-Ras(Q61R) (Fig. 2c). In contrast, compound **6**, incorporating a 3-aminopyrrolidinyl linker, reached maximum labeling in under 20 minutes (Fig. 2c; mass spectrum: Extended Data Fig. 3a). Encouraged by these results, we hypothesized that cyclization of the 3-aminopyrrolidinyl linker might further improve the modification rate, similar to previous findings that led to the development of MRTX1133.^56^ Indeed, compound **7**, which is based on the bicyclic 3-aminopyrrolidinyl modified K-Ras(Q61R)•GDP at a faster rate (Fig. 2c; mass spectrum: Extended Data Fig. 3b). The covalent modification with **7** is highly selective for the mutant R61 in K-Ras(Q61R), and **7** does not react with wild-type K-Ras or other common K-Ras mutants (Fig. 2d). To examine the effect of this modification, we conducted differential scanning fluorimetry (DSF) experiments. We detected a significant increase in thermal stability of the K-Ras(Q61R)•GDP protein by 13.4 °C when it was modified with **7** (Extended Data Fig. 3c). In addition to increased thermal stability, the rate of intrinsic and EDTA-mediated nucleotide exchange was significantly decreased upon modification with **7** (Extended Data Fig. 3d). However, compound **7** did not inhibit cell growth of MOLM-13 cells expressing K-Ras(Q61R) (Extended Data Fig. 3e), which we attribute to the low cellular stability of glyoxals.^31^ Hence, we decided to focus our investigation on targeting K-Ras(Q61K), owing to the recent advances in covalent lysine targeting warheads.^42,62–65^ We also included K-Ras(Q61H) in these studies since K-Ras (Q61H) is the most common position 61 substitution in K-Ras^3^ and some warheads have been reported to target both side chains.^35,53,61^

### Covalent targeting K-Ras(Q61K) and K-Ras(Q61H)

To covalently target the mutant lysine of K-Ras(Q61K), we adapted the strategy used for the covalent modification of R61 in K-Ras(Q61R) but substituted the phenylglyoxal with a lysine-reactive warhead. We initially opted for an aromatic sulfonyl fluoride as a warhead and linked 4-(fluorosulfonyl)benzoic acid to the bicyclic diamine vector identified for K-Ras(Q61R) to yield compound **8** (Fig. 3a). We next incubated **8** with recombinant K-Ras(Q61K) protein and acquired intact protein MS. The modification of K-Ras(Q61K) reached maximum labeling in under 80 minutes (Fig. 3b; mass spectrum: Extended Data Fig. 4a). Compound **8** also covalently modified the mutant histidine of the K-Ras(Q61H) protein (Fig. 3b; mass spectrum: Extended Data Fig. 4b). While the covalent targeting of histidine residues with sulfonyl fluorides has been described previously, the adduct was reported to be unstable^35^, and has been applied in only a few cases^66^.

**Fig. 3:**
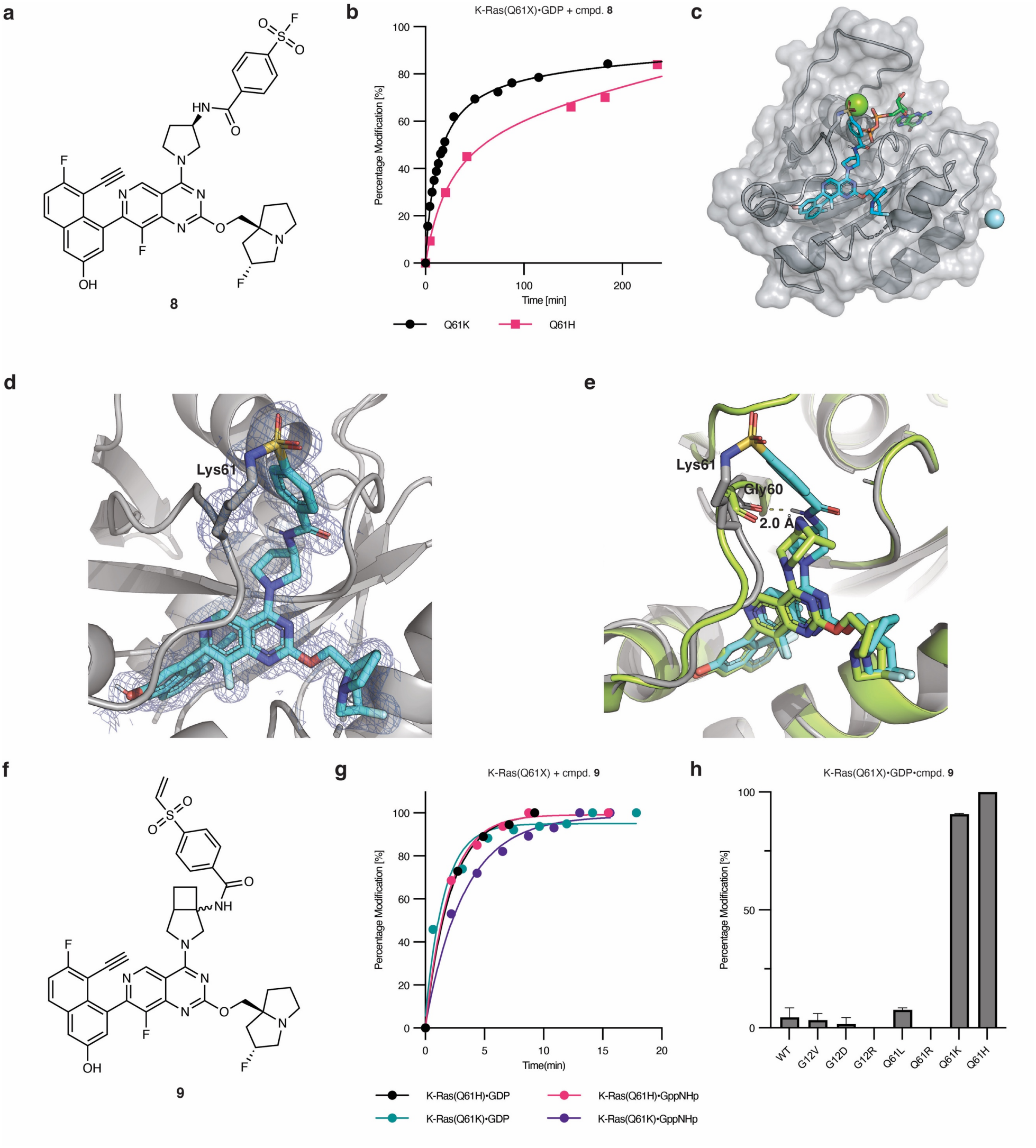
Covalent targeting of K-Ras(Q61K) and K-Ras(Q61H) via sulfonyl fluoride and vinyl sulfone electrophiles. **a**, Chemical structure of sulfonyl fluoride-containing cmpd. **8**. **b**, Kinetics of K-Ras(Q61K) (1 µM, pH 8.0) or K-Ras(Q61H) (1 µM, pH 7.4) labeling with cmpd. **8** (50 µM). Data are representative of two independent experiments. **c**, Co-crystal structure of H-Ras(Q61K,Q95H)•GDP•cmpd. **8** (PDB: 9Z4V). **d**, 2Fo–Fc electron density map for cmpd. **8** (1.0 σ, blue mesh) and Lys61. **e**, Alignment of structure in panel **c** to K-Ras(G12D)•GDP•MRTX1133 (7RPZ, lime). **f**, Chemical structure of vinyl sulfone containing cmpd. **9**. **g**, Kinetics of K-Ras(Q61K) (1 µM, pH 8.0) or K-Ras(Q61H) (1 µM, pH 7.4) labeling with cmpd. **9** (50 µM). Data are representative of two independent experiments. **h**, Covalent modification between K-Ras mutants (1 µM) and cmpd. **9** (50 µM, 30 min). Data are presented as mean ± s.d. (n = 3).

To understand the unique geometric requirements for modification of the mutant Q61X residues, we tried to solve a co-crystal structure of **8** bound to the K-Ras(Q61K) protein. However, multiple crystallization attempts did not produce diffraction-quality crystals. Therefore, we utilized an H-Ras(Q95H) mutant that was previously used to restore MRTX1133 activity against the S-IIP of H-Ras in biochemical assays.^67^ We reasoned that since H-Ras is often used as a model for all Ras isoforms in structural biology because of its better crystallization behavior,^68^ the H-Ras(Q61K,Q95H) model might facilitate crystallization and preserve the same interactions with compound **8** as K-Ras(Q61K). Using this model system, we solved a 1.65 Å X-ray co-crystal structure of H-Ras(Q61K, Q95H)•GDP bound to **8** (Fig. 3c,d, PDB: 9Z4V). We observed a similar binding mode for **8** in H-Ras(Q61K, Q95H)•GDP as for MRTX1133 in K-Ras(G12D) (PDB: 7RPZ), including key interactions with H95 and Y96, which reinforces H-Ras(Q95H) as a model system. However, compared to MRTX1133, the 3-aminopyrrolidine moiety in **8** is oriented upwards towards Switch-II instead of towards G12D as in MRTX1133 (Fig. 3e). Crucially, the amide in **8** forms a 2.0 Å hydrogen bond with the carbonyl oxygen of Gly60. A similar hydrogen bond with Gly60 is formed by the piperazine of MRTX1133, which is essential for its inhibitory effect^56,69^. We therefore hypothesize that the 3-aminopyrrolidine linker preorganizes the warhead for the covalent engagement of the mutant Q61 via hydrogen bonding with Gly60, whereas this is not the case for the positioning of other diamines. However, when we probed **8** for cellular activity in MOLM-13 cells expressing either K-Ras(Q61K) or K-Ras(Q61H), we did not observe an inhibitory effect on cell growth (Extended Data Fig. 4c). We attributed this to the low stability of aromatic sulfonyl fluorides and the low rate of modification with compound **8**.^35,70^

Based on previous reports on the bioconjugation of histidine residues in proteins, we became interested in phenyl vinyl sulfone as an alternative warhead to sulfonyl fluorides.^71,72^ A recent report made use of sulfonylethyl carbamates as a prodrug to phenyl vinyl sulfone to target His67 in carbonic anhydrase IX.^73^ We linked 4-(vinylsulfonyl)benzoic acid to the bridged aminopyrrolidine via an amide coupling to yield compound **9** (Fig. 3f). Indeed, the quantitative covalent modification of K-Ras(Q61H) with **9** was detected in under 15 minutes via intact protein MS (Fig. 3g; mass spectrum: Extended Data Fig. 5a). Consistent with previous reports of phenyl vinyl sulfone used as a lysine warhead in a CDK2 inhibitor^74^, compound **9** also modified recombinant K-Ras(Q61K) protein, even though the rate of modification was lower than for K-Ras(Q61H) (Fig. 3g; mass spectrum: Extended Data Fig. 5b). Conversely, no significant modification with **9** was detected for other common K-Ras mutant proteins, demonstrating the selective modification of the mutant amino acid of either K-Ras(Q61H) and K-Ras(Q61K) (Fig. 3h). The modification with **9** stabilized the K-Ras(Q61K) protein towards thermal denaturation by 27.4 °C (Extended Data Fig. 5c) and K-Ras(Q61H) by 26.1 °C (Extended Data Fig. 5d). Furthermore, modification with **9** inhibited both the intrinsic and EDTA-mediated exchange of recombinant K-Ras(Q61K) and K-Ras(Q61H) oncoproteins (Extended data Fig. 5e, f).

Similar to compound **8**, compound **9** did not inhibit the cell growth of MOLM-13 cells expressing K-Ras(Q61H) (Extended Data Fig. 5g). We hypothesized that the high reactivity of the vinyl sulfone makes the warhead susceptible to hydrolysis or conjugation to cellularly abundant thiols. The low stability of phenyl vinyl sulfones in plasma has been previously reported.^75^

We next synthesized **10**, containing an intrinsically less reactive fluorosulfate warhead^34,37,48,50–53^ (Fig. 4a). Despite its lower electrophilicity, we could observe the quantitative modification of recombinant K-Ras(Q61H) with **10** via intact protein MS, with a bias in favor of the GppNHp state compared to the GDP state (Fig. 4b; mass spectrum: Extended Data Fig. 6a). Although **10** modified the recombinant protein at a slower rate than **9**, compound **10** demonstrated an increased stability in PBS pH 7.4, both in the presence or absence of 5 mM glutathione (GSH) (Fig. 4c). In contrast, **10** did not modify K-Ras(Q61K)•GDP after an incubation of 4 or 19 h (data not shown).

**Fig. 4:**
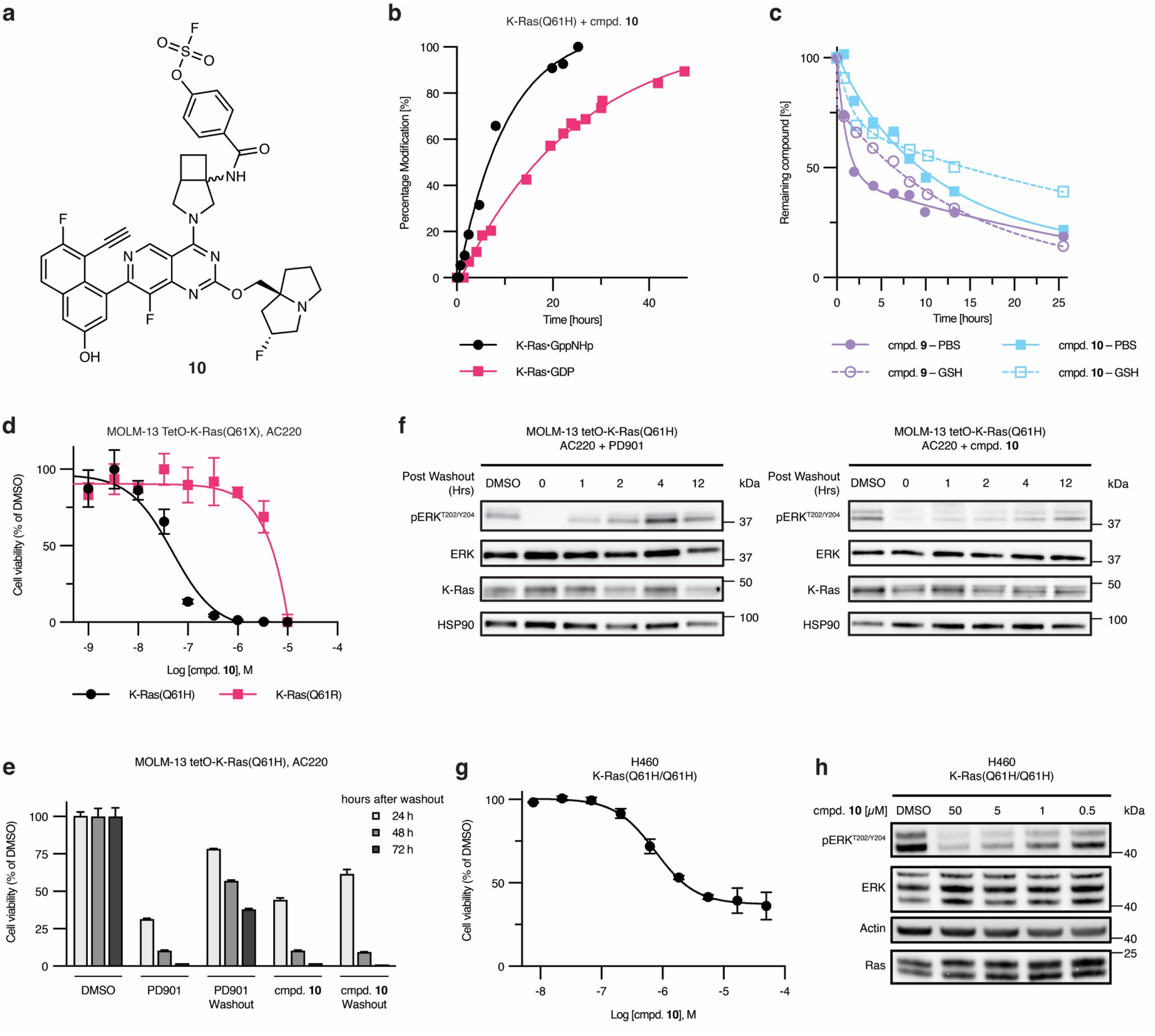
**Cellular inhibition of K-Ras(Q61H) signaling via a fluorosulfate-based electrophile. a**, Chemical structure of fluorosulfate-containing cmpd. **10**. **b**, Kinetics of K-Ras(Q61H) (1 µM, pH 7.4) labeling with cmpd. **10** (50 µM). Data are representative of two independent experiments. **c**, Stability in PBS (pH 7.4) and in PBS + 5 mM GSH. Data are representative of two independent experiments. **d**, Relative growth of isogenic MOLM-13 cells expressing K-Ras(Q61H) or K-Ras(Q61R) after 72 h treatment with AC220 and cmpd. **10**. Data are presented as mean ± s.d. (n = 3) and are representative of two independent experiments **e**, Relative growth of isogenic MOLM-13 cells expressing K-Ras(Q61H) after treatment with AC220 and either cmpd. **10** or PD901 for 6 h, followed by optional washout and incubation for the indicated times (24–72 h). **f**, Immunoblot of MOLM-13 cells expressing K-Ras(Q61H) treated with AC220 and either cmpd. **10** (1 µM) or PD901 (10 nM) for 6 h, with or without subsequent washout. Data are representative of two independent experiments. **g**, Relative growth of H460 cells expressing K-Ras(Q61H/Q61H) after 72 h treatment with cmpd. **10**. Data are presented as mean ± s.d. (n = 3) and are representative of two independent experiments. **h**, Immunoblot of H460 cells after treatment with cmpd. **10** for 12 h. Data are representative of two independent experiments.

Compound **10** inhibited cell growth of MOLM-13 cells expressing K-Ras(Q61H) over the course of 72 h with an IC50 of 51 nM and a 28-fold selectivity over isogenic MOLM-13 cells expressing K-Ras(Q61R) (Fig. 4d). To demonstrate that the cell growth inhibition by **10** is due to its irreversible binding to K-Ras(Q61H), we performed cell growth assays where the drug was washed out after 6 h of incubation. Cell viability was then determined after 24, 48, and 72 h. In this assay, if the drug acts through a covalent, irreversible mechanism, we expect the washout not to affect the potency since the covalent modification persists after washout. Indeed, when we incubated cells with the reversible MEK inhibitor PD901, drug washout rescued cell growth, whereas the effect of **10** on the cell growth persisted after washout (Fig. 4e).

Next, we confirmed the specific inhibition of downstream signaling of **10** by western blotting, where we observed a dose-dependent reduction of ERK phosphorylation (Extended Data Fig. 6b). To confirm that the inhibitory effect is due to the covalency of **10**, we washed out the drug after 6 h of incubation, after which we immunoblotted for phospho-ERK. While washout of the reversible MEK inhibitor PD901 restored phosphorylation of ERK after 1 hour, the inhibitory effect of **10** remained for over 4 h (Fig. 4f). Finally, we assessed whether **10** would be active in a patient-derived cancer cell line. We chose H460 cells, an NSCLC cell line with homozygous expression of K-Ras(Q61H). When **10** was incubated with H460 cells for 72 h, cell viability was decreased with an EC50 of 762 nM (Fig. 4g), whereas compound **9** was inactive (Extended Data Fig. 6c). Next, we confirmed that **10** inhibits downstream signaling of K-Ras(Q61H) via western blotting for phospho-ERK. Indeed, incubation with **10** led to a dose-dependent inhibition of phospho-ERK. Additionally, the treatment with **10** shifted the Ras band towards a higher molecular weight, indicating the formation of the covalent adduct (Fig. 4h). Overall, this demonstrates that **10** is a covalent modifier of K-Ras(Q61H) and leads to the specific inhibition of downstream signaling.

## Discussion

The recent success of K-Ras(G12C) inhibitors has fueled the development of inhibitors covalently targeting other G12 and G13 K-Ras alleles. In contrast, Q61 hotspot mutants have evaded such strategies, despite the high prevalence of K-Ras(Q61H) and N-Ras(Q61X)-driven cancers. Translating the existing small molecules to therapeutically target Q61 mutations is challenging because the Q61 mutants (Arg, Lys, His) each require a distinct covalent chemistry approach. In contrast to cysteine, these amino acids are less reactive, and the associated warhead chemistries are less developed. Furthermore, it is unlikely that a single strategy can address all Q61 mutants, due to the differences in amino acid length and the mechanism of the covalent warhead. This work, therefore, serves as an important proof-of-concept of targeting each individual Ras Q61 mutant and demonstrates how challenges in the development of covalent modifiers targeting non-cysteine amino acids can be overcome.

We initially began our study with the development and characterization of covalent modifiers of K-Ras(Q61C) as a model system. While Ras(Q61C) mutations do not occur in human cancer, this chemical genetic strategy demonstrated that the heavily predominantly GTP-loaded Q61 mutants can be targeted in cells. We then translated this strategy to the disease-relevant Q61R/H/K mutants, enabling their rapid covalent modification in vitro. However, the initial phenylglyoxal, sulfonyl fluoride and vinyl sulfone-based compounds were inactive in isogenic K-Ras(Q61X) MOLM-13 cell line models, likely due to limited warhead stability in biological systems. While glyoxals are reactive metabolites in cells,^76^ sulfonyl fluorides and phenyl vinyl sulfones suffer from their limited aqueous stability.^75,77^

To overcome these limitations, we investigated a fluorosulfate warhead that has a low intrinsic reactivity but consequently higher stability^34,37,48,50–53^. While the resulting compound **10** modified the recombinant K-Ras(Q61H) protein at a lower rate than vinyl sulfone or sulfonyl fluoride warheads, it demonstrated preferential labeling of the GppNHp state compared to the GDP state, and it demonstrated robust activity both in engineered MOLM-13 K-Ras(Q61H) and the NSCLC H460 K-Ras(Q61H/Q61H) cell lines. We hypothesize that this optimization favoring warhead stability over reactivity enables cellular activity, and we believe that similar considerations will be key to subsequently target Q61R and Q61K oncoproteins in cells. Lastly, this highlights the need to develop novel covalent warheads that are reactive for their target amino acid but also demonstrate high cellular stability.

Finally, we believe that our strategy can serve as a starting point to covalently target N-Ras(Q61X) driven cancers. We and others have recently reported that some S-IIP-based inhibitors are capable of engaging other GTPases besides K-Ras, such as H-Ras or N-Ras.^78,79^ Since our study was limited to the K-Ras selective MRTX1133 scaffold, we observed only low potency against the N-Ras(Q61X) oncoproteins. By using higher-affinity N-Ras targeting scaffolds, this approach could be translated to enable the covalent targeting of N-Ras(Q61X) oncoproteins, although much optimization might be required.

Our study is the first to covalently target K-Ras(Q61H), which accounts for 44% of all Q61X mutations in K-Ras. While this study does not address Q61 mutants in N-Ras, K-Ras(Q61H) represents an estimated 10,000 new patients annually in the US. This work overall expands the covalent chemistry toolbox for Ras targeting and, more broadly, for targeting less reactive amino acids.

## Methods

### Recombinant protein expression and purification

His6-MBP-uTEV3 was a gift from Alice Ting (Addgene plasmid # 135464; http://n2t.net/addgene:135464; RRID:Addgene_135464). The TEV protease was purified as described^80^ and is referred to as His-MBP-TEV or TEV protease.

K-Ras(WT), K-Ras(Q61R), K-Ras(Q61K), K-Ras(Q61L), K-Ras(Q61C) encoding human K-Ras (a.a. 1-169) and H-Ras(Q61K/Q95H) encoding human H-Ras(a.a. 1-166) cyslight (CL) (C51S/C80L/C118S) were synthesized by Genscript into pJExpress411. K-Ras(Q61H) was prepared from K-Ras(WT) using a Q5®-site-directed mutagenesis kit (NEB) according to the protocol of the manufacturer. The resulting constructs contain an N-terminal 6xHis-tag and a TEV cleavage site (ENLYFQG). The plasmid sequences were verified by whole plasmid sequencing from Primordium and stored at -20 °C.

The proteins were expressed and purified following previously reported protocols.^10^ Briefly, chemically competent BL21(DE3) cells (NEB) were transformed with the respective plasmid and grown on LB agar plates containing 50 μg/mL carbenicillin (H-Ras) or 50 μg/mL kanamycin (K-Ras). The bacteria were grown in 10 mL LB media containing the respective antibiotic (H-Ras: 50 μg/mL carbenicillin; K-Ras: 50 μg/mL kanamycin) overnight at 37 °C at 220 rpm. 5 mL of the culture was used to inoculate a 1 L culture of TB media containing the respective antibiotic. The culture was incubated at 37 °C at 220 rpm until the optical density reached 0.4-0.6 (typically 1.5-2 h). The incubator temperature was then lowered to 18 °C. After 20 min, protein expression was induced by the addition of isopropyl β-D-1-thiogalactopyranoside (IPTG) to a final concentration of 1 mM. The cultures were shaken (>16 h) at 18 °C at 220 rpm, after which the cells were harvested via centrifugation (6,500 x g, 10 min). The cell pellet was resuspended in lysis buffer (20 mM Tris pH 8.0, 500 mM NaCl, 5 mM imidazole) containing cOmplete™, EDTA-free protease inhibitor cocktail at the recommended working concentration. The cells were then lysed by sonication (Branson Ultrasonics Sonifier S450, (40% duty cycle for 2 x 5 min cycle) on wet ice, and the lysate was clarified by centrifugation (19,000 x g, 30 min, 4 °C). The proteins were purified by immobilized metal affinity chromatography (IMAC). For 1 L of bacterial culture, 2 mL of Co-TALON resin (Clonetech, Takara Bio USA) was washed with 2 mL of lysis buffer three times. 2 mL of that slurry was incubated with the lysate from 1 L of bacterial culture for 1 h at 4 °C with constant end-to-end mixing. The beads were washed with 50 mL of lysis buffer using positive air pressure. The protein was eluted in a single fraction via the addition of 5 mL of elution buffer (500 mM NaCl, 20 mM Tris pH 8.0, 250 mM imidazole) and collected in a dialysis cartridge (10K MWCO, Fisher Scientific). GDP (5 mg) and His-MBP-TEV^80^ (1 mg) were added and the protein was dialyzed overnight at 4 °C against TEV cleavage buffer (300 mM NaCl, 20 mM Tris pH 8.0, 5 mM imidazole, 1 mM DTT, 0.5 mM EDTA). Quantitative TEV cleavage was confirmed through intact protein mass spectrometry, after which MgCl_2_ was added to a final concentration of 5 mM to quench the remaining EDTA. The protein solution was then incubated with 1 mL of washed Ni-NTA beads (Qiagen) for 1 h at 4 °C with constant end-to-end mixing to remove any His-tagged protein and the TEV protease. The beads were filtered off, and the remaining solution containing the cleaved protein was concentrated using a 3K MWCO centrifugal concentration (Amicon-4, Millipore) to a final volume of 1.5 mL. The solution was centrifuged at 21000 x g at 4 °C for >10 min, and the protein was purified by size exclusion chromatography using a Superdex 75 10/300 GL column (GE Healthcare Life Sciences) using SEC Buffer (20 mM HEPES pH 7.4, 150 mM NaCl, 1 mM MgCl_2_) (4 °C, 0.5 mL/min) with detection at 280 nm. The fractions were analyzed through intact-protein mass spectrometry, and fractions containing the target protein were collected. The combined fractions were concentrated (3K MWCO, Amicon-4, Millipore) to the desired concentration (typically >100 μM), centrifuged at 21000 x g at 4 °C for >10 minutes to remove residual precipitate, and aliquots flash-frozen in liquid nitrogen. The proteins were stored at -80 °C until needed for an experiment. Thawed protein aliquots were stored at 4 °C and discarded after one week.

To prepare GppNHp-bound Ras proteins, 1.5 mL of the respective protein at a concentration of 3 mg/mL was mixed with 3 mg of GppNHp and EDTA (final concentration of 25 mM). The solution was incubated at room temperature for 1 h, after which the solution was added to a desalting column (PD-10, Cytiva) to exchange into a phosphatase buffer (32 mM Tris pH 8.0, 200 mM ammonium sulfate, 0.1 mM ZnCl_2_). 30 units of alkaline phosphatase (NEB Quick CIP) were added along with 2 mg of GppNHp, and the resulting solution was incubated at 4 °C for 1 h. MgCl_2_ was added to a final concentration of 30 mM to quench the remaining EDTA, and the proteins were purified by size-exclusion chromatography as described above.

### Intact protein mass spectrometry

Compounds were prepared as 5 mM (50x) stock solutions in DMSO. Ras proteins were diluted with SEC Buffer (20 mM HEPES pH 7.4, 150 mM NaCl, 1 mM MgCl_2_) at the indicated pH to a concentration of 1 μM. In a typical reaction, 1 μL of 5 mM DMSO compound stock was mixed with 99 μL of 1 μM Ras protein, and the resulting mixture was incubated for the indicated amount of time. The extent of the covalent modification was assessed by electrospray mass spectrometry using a Waters Xevo G2-XS system equipped with an Acquity UPLC BEH C4 1.7 μm column. The mobile phase was a linear gradient of 5–95% acetonitrile/water + 0.05% formic acid. For kinetic measurements, injection time stamps were used to calculate the elapsed time.

### Differential scanning fluorimetry

The Ras protein was diluted with SEC Buffer (20 mM HEPES pH 7.4, 150 mM NaCl, 1 mM MgCl_2_) to a final concentration of 2 μM. The respective compound (5 mM stock, final 50 μM) or DMSO was mixed with the protein and incubated at room temperature until intact protein mass spectrometry indicated quantitative covalent modification. Both unmodified (DMSO control) and compound-modified proteins were desalted using a Zeba™ spin desalting column following the manufacturer’s protocol. 99 μL of that solution was subsequently mixed with 1 μL of SYPRO™ Orange (500x), and 25 μL of that solution was pipetted into the wells of a white 96-well PCR plate in triplicate. The fluorescence was measured every 30 s in 0.5 °C intervals ranging from 25 °C to 95 °C on a Bio-Rad CFX96 qPCR system using the FRET setting. The melting temperatures T_m_ were determined as the temperature corresponding to the maximum of the first derivative of the curve via Prism.

### Nucleotide Exchange Assay

The Ras protein was diluted with SEC buffer (20 mM HEPES pH 7.5, 150 mM NaCl, 1 mM MgCl_2_) to a final concentration of 2 μM. The respective compound (5 mM DMSO stock, final 50 μM) or DMSO was mixed with the protein and incubated at room temperature until intact-protein mass spectrometry indicated the quantitative covalent modification. Proteins were desalted using a Zeba™ spin desalting column. 12 µL of this solution (in triplicate for each condition) was added to the wells of a black 384-well low-volume assay plate (Corning 4514). 3 µL of either SEC buffer, 5 µM SOS, or 40 mM EDTA in SEC buffer was added using a multichannel pipette. The plate was immediately placed in a TECAN Spark 20M plate reader, and fluorescence for BODIPY (Ex 488 nm, Em 520 nm) was read every 60 s for 1 h. Fluorescence intensity was normalized to values at time 0 and plotted against time.

### X-Ray crystallography

H-Ras(Q61K/Q95H) cyslight (C51S/C80L/C118S) bound to GDP purified by size exclusion chromatography was diluted in 4 mL of SEC (20 mM HEPES pH 8.0, 150 mM NaCl, 1 mM MgCl_2_) to a final concentration of 90 μM. Compound **9** was added as a 50 mM solution in DMSO to a final concentration of 500 μM. The mixture was allowed to incubate at room temperature for 4 h, after which LC-MS analysis of the reaction mixture showed full conversion to a single covalent adduct. The reaction mixture was concentrated using a 3K MWCO Amicon® Ultra Centrifugal Filter, and the adduct was purified by size exclusion chromatography (Superdex75, 20 mM HEPES pH 7.5, 150 mM NaCl, 1 mM MgCl_2_) and concentrated to 40 mg/mL. For crystallization, 0.3 μL of the protein was mixed with 0.3 μL of well buffer containing 0.2 M sodium fluoride and 20% w/v PEG 3350. Crystals were grown at 20.0 °C in a 96-well plate using the hanging-drop vapor diffusion method. Maximal crystal growth was achieved after 3 days. The crystals were transferred to a cryoprotectant solution (0.2 M sodium fluoride and 20% w/v PEG 3350, 25% ethylene glycol) and flash-frozen in liquid nitrogen.

### X-Ray Data Collection and Structure Determination

The dataset was collected at the Advanced Light Source beamline 8.2.2 with X-rays at a wavelength of 0.999907 Å. The dataset was indexed and integrated using iMosflm^81^, scaled with Scala^82^ and solved by molecular replacement using Phaser^83^ in the CCP4 software suite^84^. The crystal structure of GDP-bound K-Ras(G12D)•GDP•MRTX1133 adduct (PDB code: 7RPZ) was used as the initial model. The structure was manually refined with Coot^85^ and PHENIX^86^. Figures were prepared using PyMOL (Schrödinger).

### Stability of compounds in PBS

The respective compound (1 µL, 10 mM stock in DMSO) was diluted in PBS (999 µL, pH 7.4) in the presence or absence of 5 mM reduced GSH. At specified time points, aliquots were taken, and the amount of intact compound was analyzed on a Waters Xevo G2-XS Quadrupole-TOF system equipped with an Acquity UPLC BEH C18 1.7 µm column for multiple-reaction monitoring for the 1+ precursor of respective compound (precursor > precursor) with target enhancement and low collision energy (0–2 eV).

### Cell culture

NCI-H460 cell line was obtained from the Cell and Genome Engineering Core at the University of California, San Francisco and cultured in ATCC-formulated RPMI-1640 medium, (Catalog No. 30-2001) containing 10% FBS (Atlas Biologicals). Early-passage MOLM-13 cells (Leibniz Institute DSMZ - German Collection of Microorganisms and Cell Cultures GmbH) were cultured in RPMI media (HyClone) containing 10% FBS (Corning), 1% penicillin-streptomycin (Thermo Fisher), and 1% GlutaMAX (Thermo Fisher). The plasmids pCW57.1 (Addgene 41393), pDONR223 KRAS WT (Addgene 81751), and pDONR223 NRAS WT (Addgene 82151) were used to generate doxycycline-inducible KRAS and NRAS constructs as previously described.^60,78^ KRAS or NRAS mutagenesis on the aforementioned inducible vectors was performed with the QuikChange II XL Site-Directed Mutagenesis Kit (Agilent). Lentiviral backbone, packaging (psPAX2) and envelope (VSV-G) plasmids were transfected into 293T lenti-X cells (Takara Bio). Supernatant was collected 24-48 h post-transfection and applied to MOLM-13 cells with polybrene for transduction. Cells were spin-infected at 800 x g for 2 h at 37 °C. Transduced cells were treated with 2 μg/mL doxycycline (Sigma) for 24 h and sorted for mCherry positivity. All cell lines were cultured for at least two generations after cryorecovery before use in assays and were tested negative for mycoplasma using MycoAlert^TM^ Mycoplasma Detection Kit (Lonza).

### MOLM-13 TetO Ras experiments

Cell viability was assessed by seeding cells into 96-well white flat bottom plates (5,000 cells/well) (Corning) and incubating for 72 h with the indicated compounds in a dilution series and 10 nM of AC220 (Selleck) and 2 μg/mL of doxycycline (Sigma) to inhibit FLT3-ITD and induce mutant Ras expression, respectively (100 μL final volume). Cell viability was assessed using a commercial CellTiter-Glo (CTG) luminescence-based assay (Promega). Immunoblotting was performed after 24 h of incubation in 2 µg/mL of doxycycline followed by the addition of 10 nM of AC220 and the indicated compounds. Washout experiments were performed using the same conditions but followed by drug washout, incubation omitting the Ras or MAPK inhibitor, and either immunoblotting or CTG at various time points.

### 2D cell viability assay

Cells were seeded into 96-well white flat-bottom plates (1,000 cells per well) (Greiner Bio-One, 655083) and incubated for 24 h. Cells were treated with the indicated compounds in a nine-point dilution series (100 μL final volume) and incubated for 72 h. Cell viability was assessed using a commercial CellTiter-Glo (CTG) luminescence-based assay (Promega). Plates were equilibrated (0.5 h, rt) before the addition of diluted CTG reagent (30 μL). Plates were placed on an orbital shaker for 0.5 h before recording luminescence using a Spark 20M (Tecan) plate reader.

### Gel electrophoresis and immunoblot

Unless otherwise noted, SDS-PAGE was run with Novex 4-12% Bis-Tris gel (Invitrogen) in MES running buffer (Invitrogen) at 200 V for 60 min following the manufacturer’s instructions. Protein bands were transferred either onto 0.2 µm nitrocellulose membranes using the iBlot3 Transfer Stacks (Thermo Fisher Scientific) or onto 0.45 µm nitrocellulose membrane (Thermo Fisher Scientific #88018) using a wet-tank transfer apparatus (Bio-Rad Criterion Blotter) in Tris-Glycine buffer with 20% methanol at 100 V for 1.5 h. Membranes were blocked in 5% BSA in TBST for 1 h at 23 °C. Primary antibody binding was performed with the indicated antibodies diluted in 5% BSA–TBST at 4 °C for at least 16 h. After washing the membrane three times with TBST (5 min each wash), secondary antibodies (goat anti-rabbit IgG-IRDye 800 and goat anti-mouse IgG-IRDye 680, Li-COR) were added as solutions in 5% BSA in TBST at the dilutions recommended by the manufacturer. Secondary antibody binding was allowed to proceed for 1 h at 23 °C. The membrane was washed three times with TBST (5 min each wash) and imaged on a ChemiDoc™ MP Imaging System.

### Contributions

J.P. designed, synthesized, characterized, tested compounds in biochemical cell assays, and analyzed crystallization data. A.R.B. and J.D.S. established and tested compounds in isogenic MOLM-13 cell lines. Q.Z., J.M., and J.P., conceptualized Q61C targeting. T.S. and Q.Z. synthesized the compounds in Ext. Data Fig. 1a. J.P., B.J.H., and K.M.S. wrote the original draft with input from all authors. B.J.H. and K.M.S. oversaw the work and obtained funding. All authors edited and approved the manuscript.

### Notes

K.M.S., J.P. and B.J.H. are inventors on patent applications filed by UCSF. K.M.S. has consulting agreements for the following companies, which involve monetary and/or stock compensation: BridGene Biosciences, Erasca, Exai, G Protein Therapeutics, Genentech, Initial Therapeutics, Kumquat Biosciences, Kura Oncology, Lyterian, Merck, Montara Therapeutics, Nextech, Revolution Medicines, Pfizer, Rezo, Tahoe, Totus, Type6 Therapeutics, Wellspring Biosciences (Araxes Pharma).

## Acknowledgments

We thank Keelan Z. Guiley for his help with crystallography and Matthew Peacock for providing recombinant Ras proteins. B.J.H. would like to thank NIH grant K08 CA256489 for funding. K.M.S. would like to thank Howard Hughes Medical Institute for funding.

---

**Extended Data Fig. 1:**
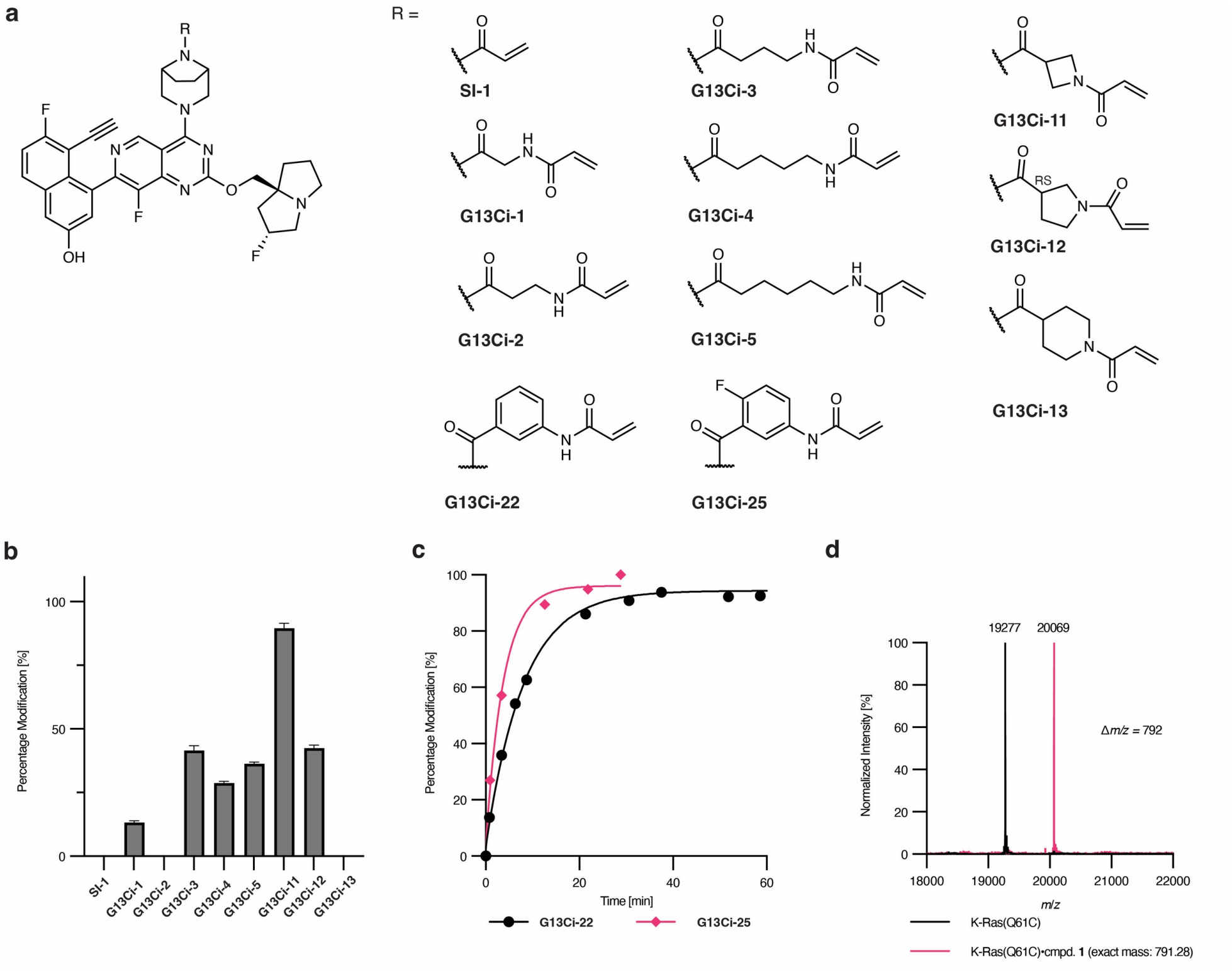
**Acrylamide screen against K-Ras(Q61C). a**, Chemical structures of the acrylamide compound collection^27^. **b**, Covalent modification of recombinant K-Ras(Q61C) (1 µM) with compounds from panel **a** (50 µM) at pH 7.4 after 6 h. Data are presented as mean ± s.d. (n = 3) **c**, Kinetics of K-Ras(Q61C) (1 µM) labeling with 50 µM G13Ci-22 or G13Ci-25 at pH 7.4. Data are representative of two independent experiments. **d**, Intact protein mass spectra of K-Ras(Q61C) and K-Ras(Q61C)•cmpd. **1** adduct.

**Extended Data Fig. 2:**
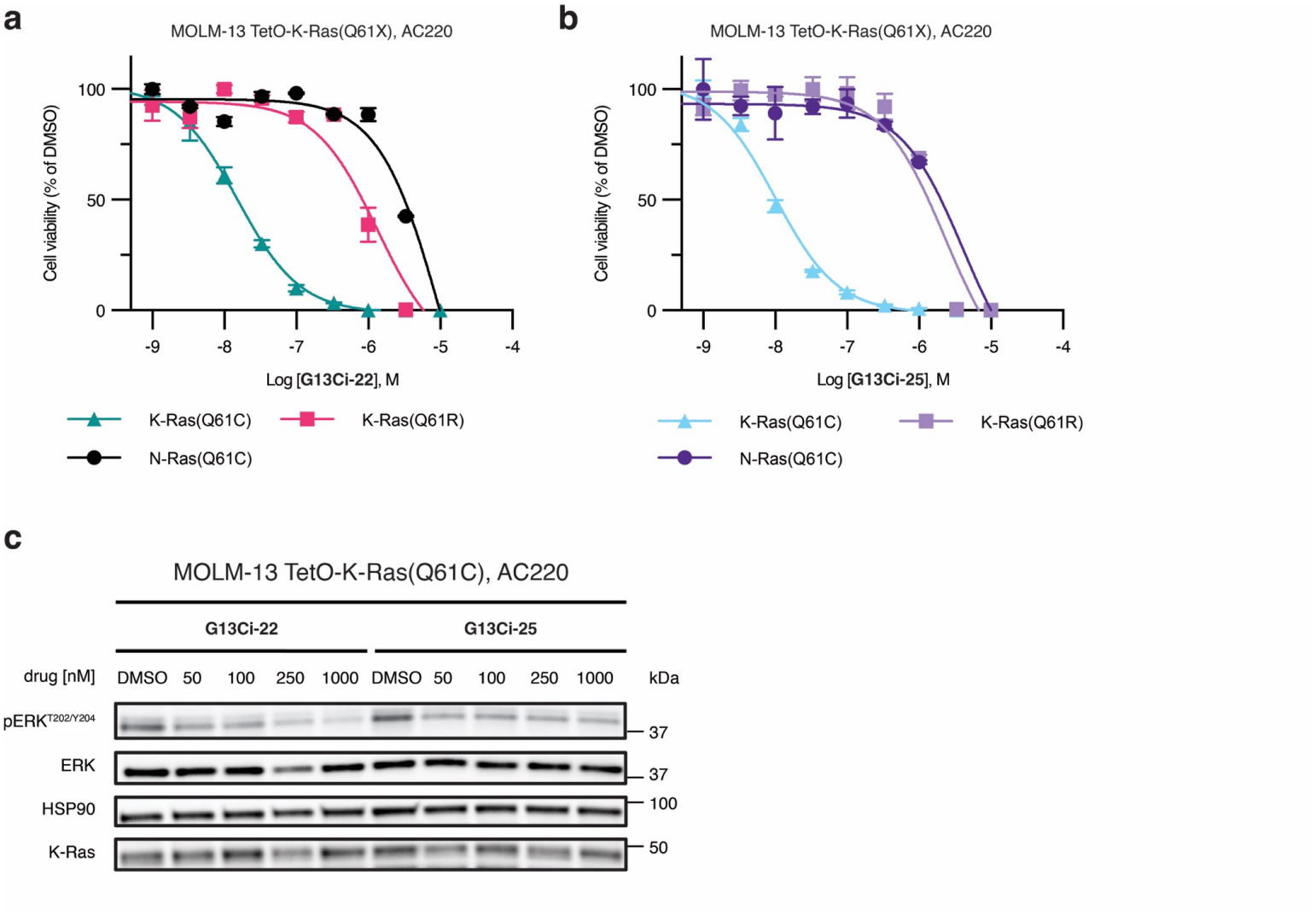
Acrylamide characterization in MOLM-13 K-Ras(Q61C) cells. **a**, Relative growth of isogenic MOLM-13 cells after 72 h treatment with AC220 and G13Ci-22. Data are presented as mean ± s.d. (n = 3) and are representative of two independent experiments. **b**, Relative growth of isogenic MOLM-13 cells after 72 h treatment with AC220 and G13Ci-25. **c**, Immunoblot of MOLM-13 cells expressing K-Ras(Q61C) treated with AC220 and either DMSO G13Ci-22, or G13Ci-25 for 6 h. Data are representative of two independent experiments.

**Extended Data Fig. 3:**
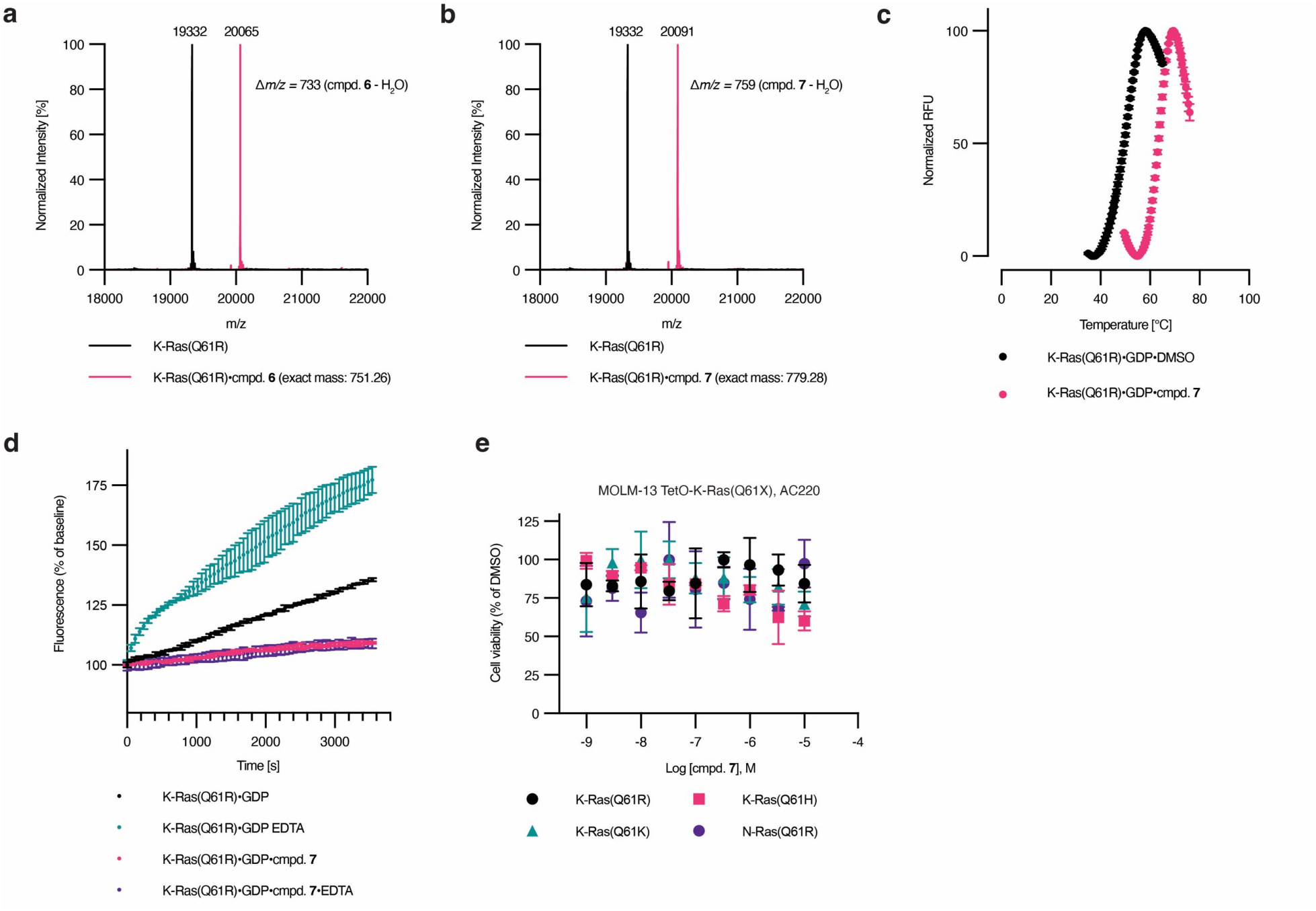
Biochemical characterization of covalent inhibitors targeting K-Ras(Q61R). **a**, Intact protein mass spectra of K-Ras(Q61R) and K-Ras(Q61R)•cmpd. **6** adduct. **b**, Intact protein mass spectra of K-Ras(Q61R) and K-Ras(Q61R)•cmpd. **7** adduct. **c**, Differential scanning fluorimetry of unmodified K-Ras(Q61R)•GDP and the K-Ras(Q61R)•GDP•cmpd. **7** complex. Data are presented as mean ± s.d. (n = 3). **d**, Intrinsic or SOS-mediated nucleotide exchange of BODIPY-GDP with K-Ras(Q61R)•GDP and K-Ras(Q61R)•GDP•cmpd. **7**. Data are presented as mean ± s.d. (n = 3) **e**, Relative growth of isogenic MOLM-13 cells after 72 h treatment with AC220 and cmpd. **7**. Data are presented as mean ± s.d. (n = 3).

**Extended Data Fig. 4:**
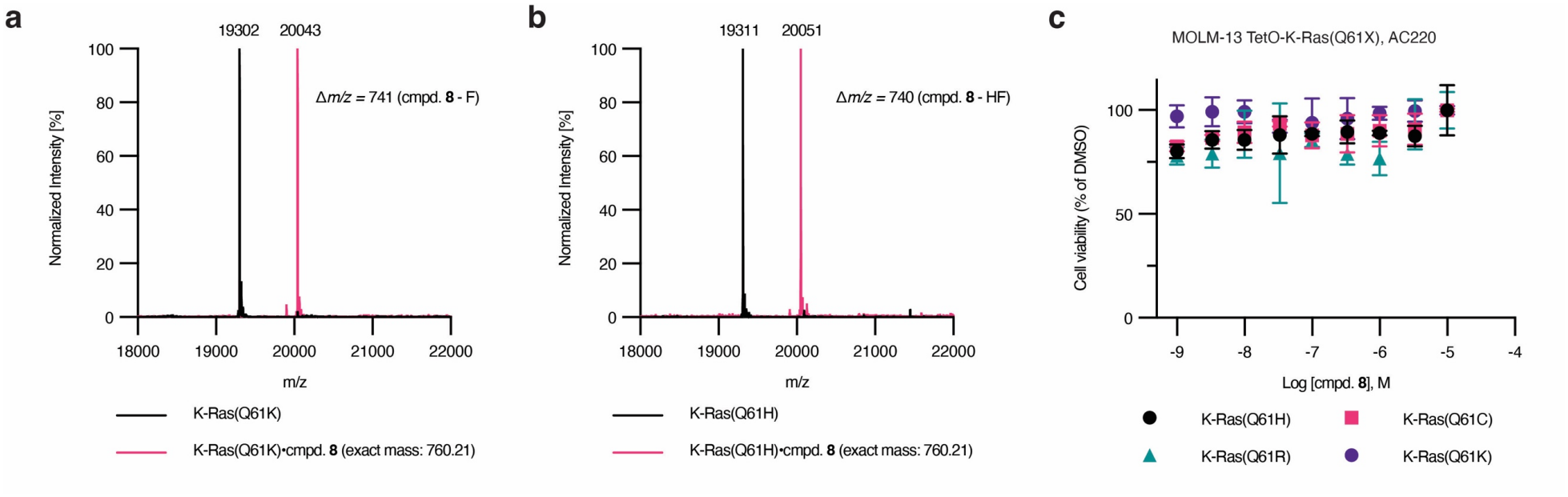
Intact Protein mass spectra and MOLM-13 experiments of cmpd. 8. **a**, Intact protein mass spectra of K-Ras(Q61H) and K-Ras(Q61H)•cmpd. **8** adduct. **b**, Intact protein mass spectra of K-Ras(Q61K) and K-Ras(Q61K)•cmpd. **8** adduct. **c**, Relative growth of isogenic MOLM-13 cells after treatment with AC220 and cmpd. **8** for 72 h. Data are presented as mean ± s.d. (n = 3).

**Extended Data Fig. 5:**
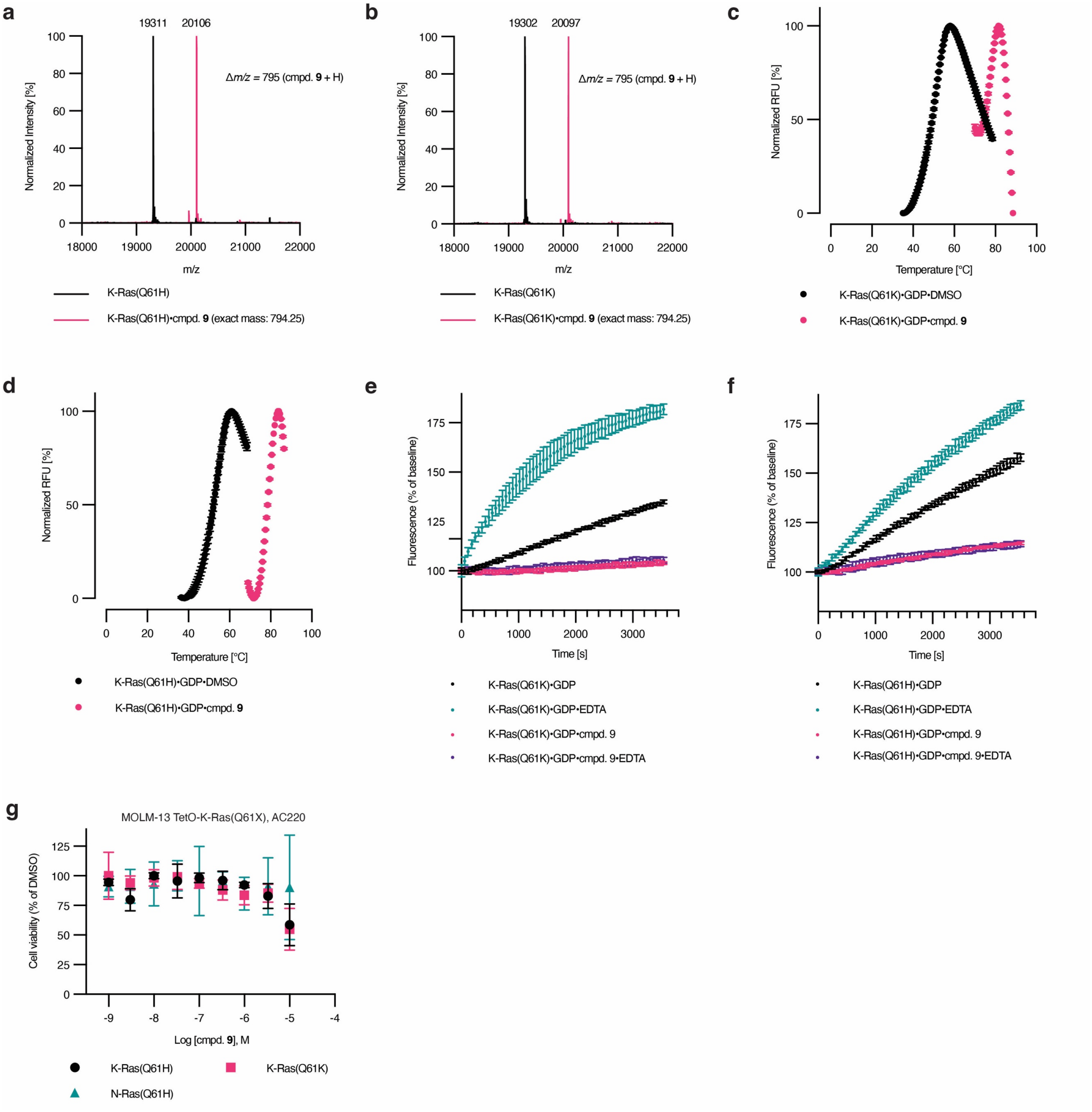
Characterization of K-Ras(Q61K) and K-Ras(Q61H) modification with cmpd 9. **a**, Intact protein mass spectra of K-Ras(Q61H) and K-Ras(Q61H)•cmpd. **9** adduct. **b**, Intact protein mass spectra of K-Ras(Q61K) and K-Ras(Q61K)•cmpd. **9** adduct. **c**, Differential scanning fluorimetry of unmodified K-Ras(Q61K)•GDP and the K-Ras(Q61K)•GDP•cmpd. **9** complex. Data are presented as mean ± s.d. (n = 3). **d**, Differential scanning fluorimetry of unmodified K-Ras(Q61H)•GDP and the K-Ras(Q61H)•GDP•cmpd. **9** complex. Data are presented as mean ± s.d. (n = 3). **e**, Intrinsic or SOS-mediated nucleotide exchange of BODIPY-GDP with K-Ras(Q61K)•GDP and K-Ras(Q61K)•GDP•cmpd. **9**. Data are presented as mean ± s.d. (n = 3). **f**, Intrinsic or SOS-mediated nucleotide exchange of BODIPY-GDP with K-Ras(Q61H)•GDP and K-Ras(Q61H)•GDP•cmpd. **9.** Data are presented as mean ± s.d. (n = 3). **g**, Relative growth of isogenic MOLM-13 cells after treatment with AC220 and cmpd. **9** for 72 h. Data are presented as mean ± s.d. (n = 3).

**Extended Data Fig. 6:**
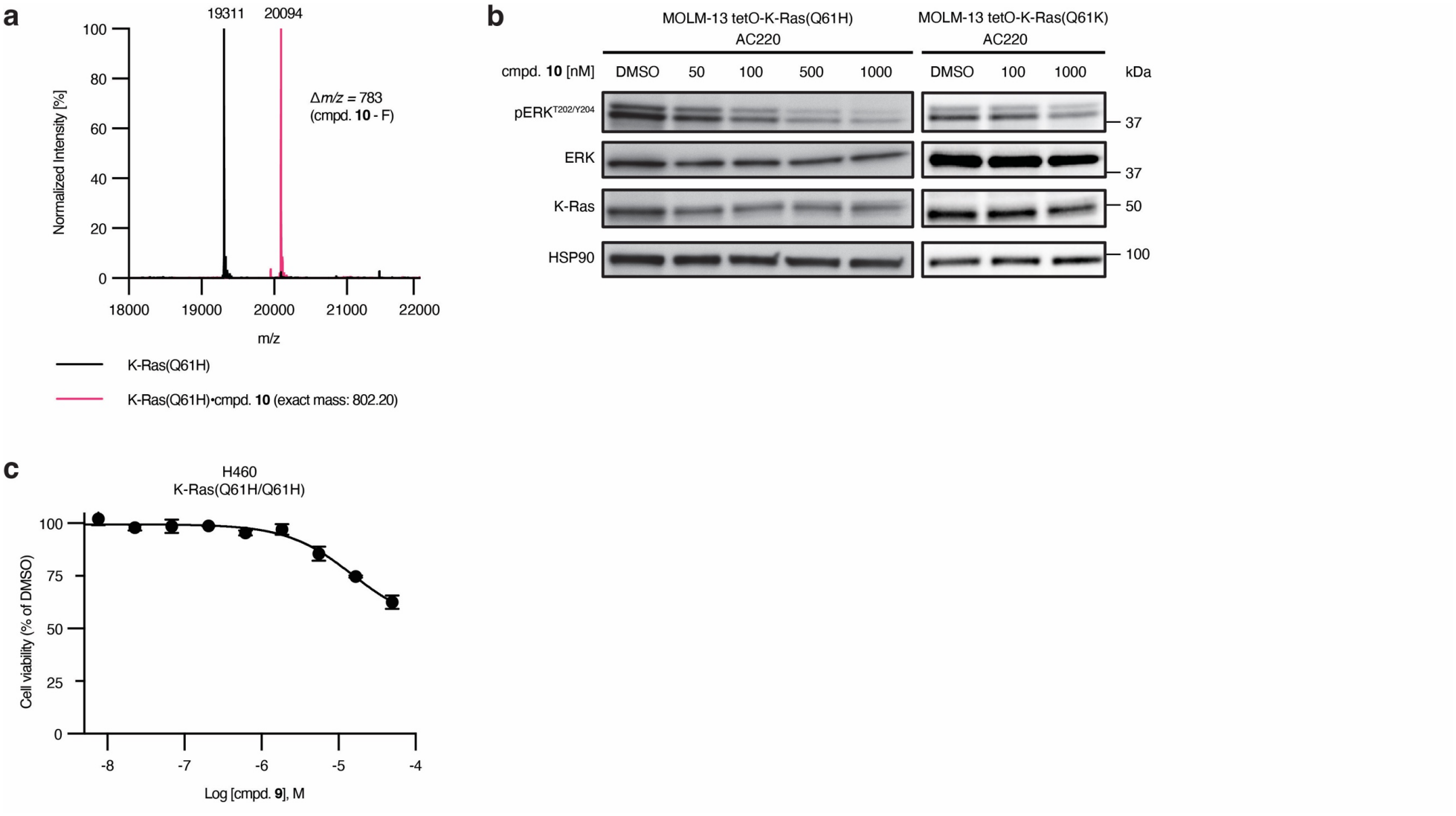
Cellular characterization of covalent modifiers of K-Ras(Q61K) and K-Ras(Q61H). **a**, Intact protein mass spectra of K-Ras(Q61H) and K-Ras(Q61H)•cmpd. **10** adduct. **b**, Immunoblot of MOLM-13 cells expressing K-Ras(Q61H) or K-Ras(Q61K) treated with AC220 and either DMSO or cmpd. **10** for 6 h. Data are representative of two independent experiments. **c**, Relative growth of H460 cells after treatment with cmpd. **9** for 72 h. Data are presented as mean ± s.d. (n = 3) and are representative of two independent experiments.

