## Supplementary Information for "Mutant-Selective Covalent Targeting of Oncogenic K-Ras(Q61H)"

[*]Corresponding author. kevan.shokat@ucsf.edu (K.M.S.).

### Table of Contents

- Supplementary Figures ... 3
  - Source Data for Fig. 1e, MOLM-13 TetO-K-Ras(Q61K) ... 3
  - Source Data for Fig. 1e, MOLM-13 TetO-K-Ras(Q61C) ... 4
  - Source Data for Fig. 4f, PD901 ... 5
  - Source Data for Fig. 4f, cmpd. 10 ... 6
  - Source Data for Fig. 4h ... 7
  - Source Data for Extended Data Fig. 2c ... 8
  - Source Data for Extended Data Fig. 6b, MOLM-13 TetO-K-Ras(Q61H) ... 9
  - Source Data for Extended Data Fig. 6b, MOLM-13 TetO-K-Ras(Q61K) ... 10
- Supplementary Tables ... 11
  - Supplementary Table 1. X-ray crystallography data collection and refinement statistics. ... 11
  - Supplementary Table 2. List of antibodies ... 12
- Chemical Synthesis ... 13
- References ... 35

### Supplementary Figures

#### Source Data for Fig. 1e, MOLM-13 TetO-K-Ras(Q61K)

Membrane 1, Bio-Rad Criterion 4-12% TGX Gels, p-ERK 1:1000 (R) CST #4370, Goat anti-Rabbit

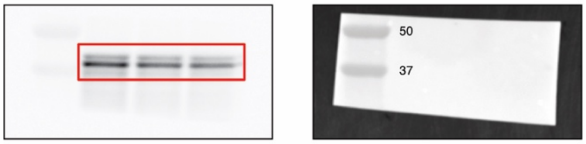

Membrane 2, Bio-Rad Criterion 4-12% TGX Gels, t-ERK 1:1000 (M) CST #9107, Goat anti-Mouse

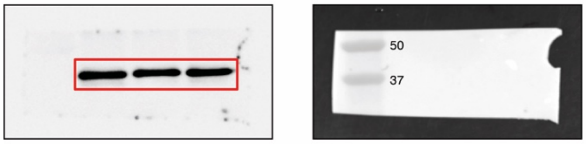

Membrane 4, Bio-Rad Criterion 4-12% TGX Gels, HSP90 1:1000 (R) CST #4874, Goat anti-Rabbit

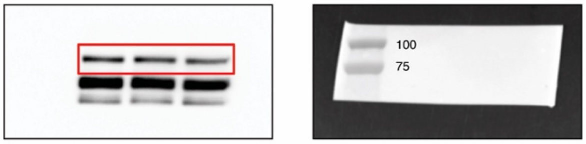

Membrane 3, Bio-Rad Criterion 4-12% TGX Gels, K-Ras 1:1000 (M) Sigma WH0003845M1, Goat anti-Mouse

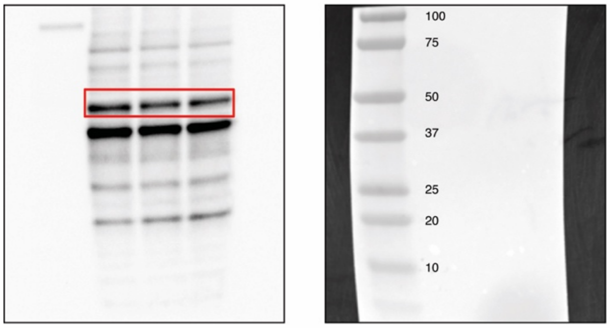

### Source Data for Fig. 1e, MOLM-13 TetO-K-Ras(Q61C)

Membrane 1, Bio-Rad Criterion 4-12% TGX Gels, p-ERK 1:1000 (R) CST #4370, Goat anti-Rabbit

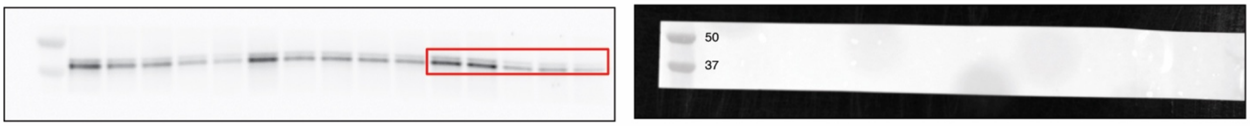

Membrane 2, Bio-Rad Criterion 4-12% TGX Gels, t-ERK 1:1000 (M) CST #9107, Goat anti-Mouse

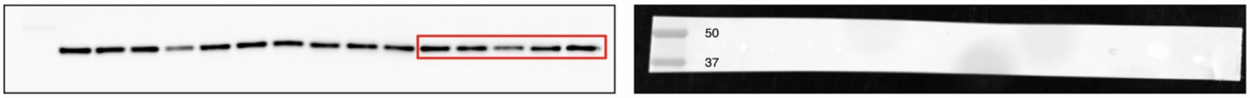

Membrane 3, Bio-Rad Criterion 4-12% TGX Gels, K-Ras 1:1000 (M) Sigma WH0003845M1, Goat anti-Mouse

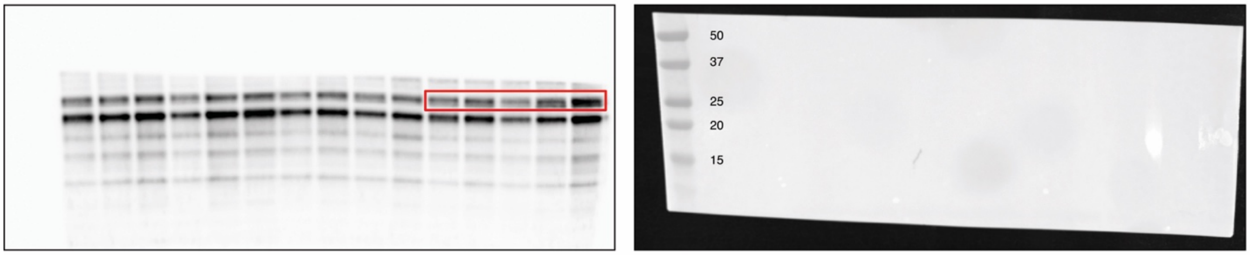

Membrane 4, Bio-Rad Criterion 4-12% TGX Gels, HSP90 1:1000 (R) CST #4874, Goat anti-Rabbit

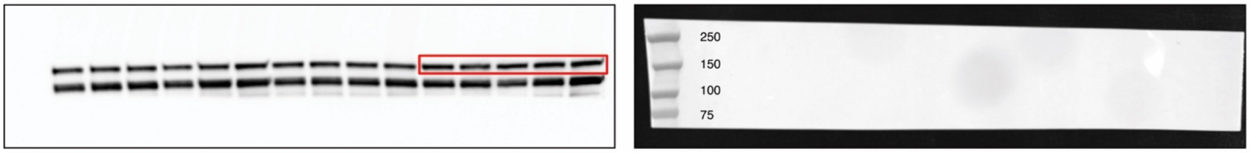

Source Data for Fig. 1e (MOLM-13 TetO–K-Ras(Q61C)) and Extended Data Fig. 2c were derived from the same original blot; the two panels show distinct cropped areas of that blot.

### Source Data for Fig. 4f, PD901

Membrane 1, Bio-Rad Criterion 4-12% TGX Gels, p-ERK 1:1000 (R) CST #4370, Goat anti-Rabbit

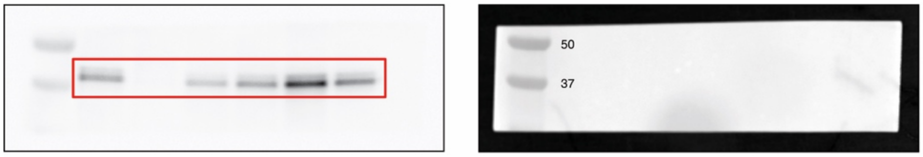

Membrane 2, Bio-Rad Criterion 4-12% TGX Gels, t-ERK 1:1000 (M) CST #9107, Goat anti-Mouse

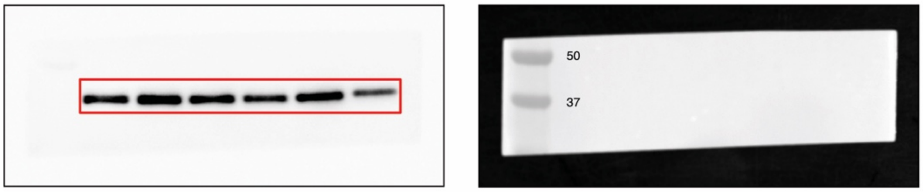

Membrane 3, Bio-Rad Criterion 4-12% TGX Gels, K-Ras 1:1000 (M) Sigma WH0003845M1, Goat anti-Mouse

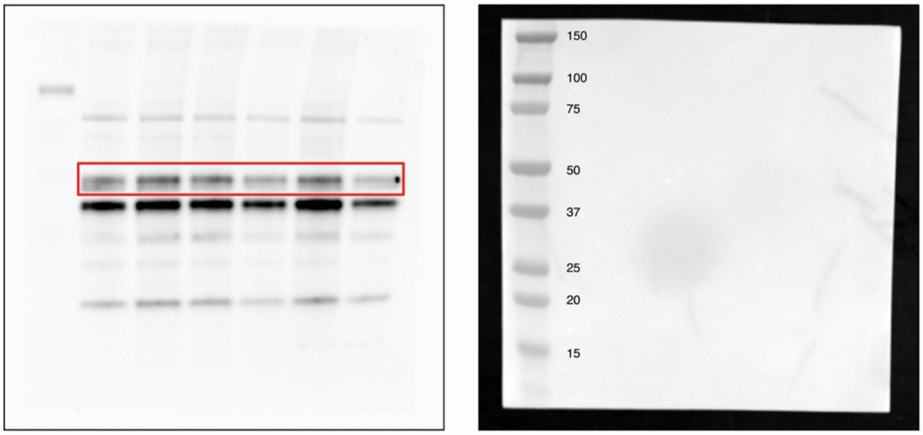

Membrane 4, Bio-Rad Criterion 4-12% TGX Gels, HSP90 1:1000 (R) CST #4874, Goat anti-Rabbit

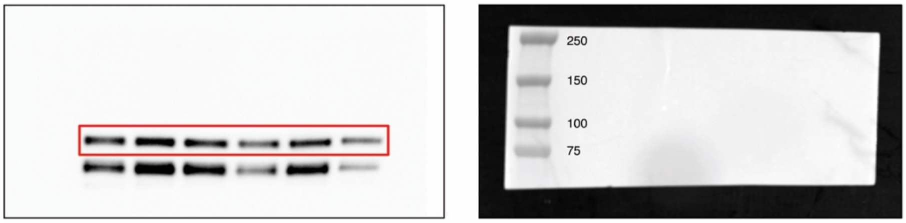

### Source Data for Fig. 4f, cmpd. 10

Membrane 1, Bio-Rad Criterion 4-12% TGX Gels, p-ERK 1:1000 (R) CST #4370, Goat anti-Rabbit

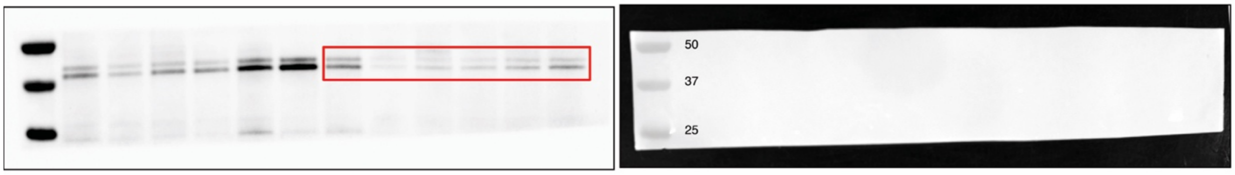

Membrane 2, Bio-Rad Criterion 4-12% TGX Gels, t-ERK 1:1000 (M) CST #9107, Goat anti-Mouse

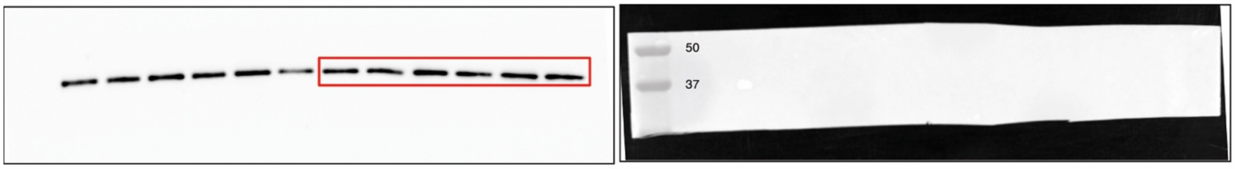

Membrane 3, Bio-Rad Criterion 4-12% TGX Gels, K-Ras 1:1000 (M) Sigma WH0003845M1, Goat anti-Mouse

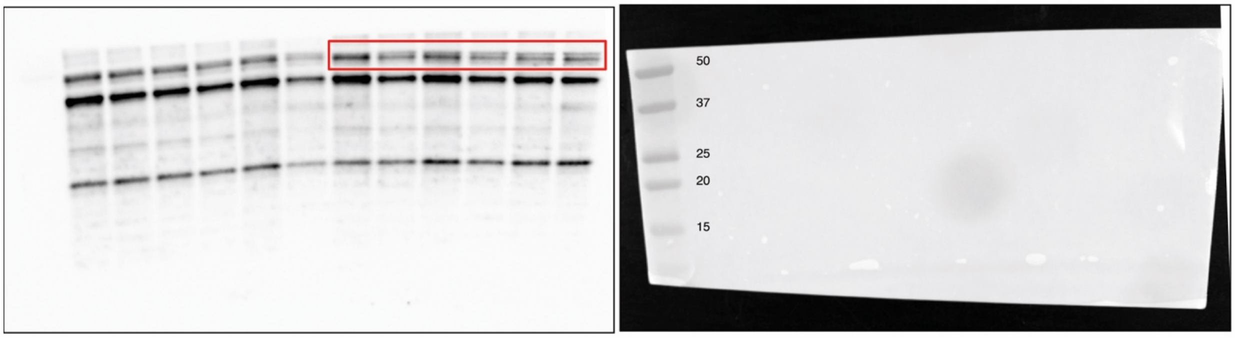

Membrane 4, Bio-Rad Criterion 4-12% TGX Gels, HSP90 1:1000 (R) CST #4874, Goat anti-Rabbit

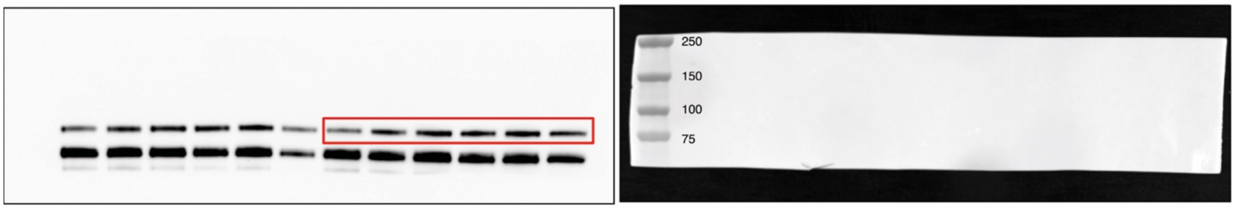

### Source Data for Fig. 4h

Membrane 2, NuPAGE Novex 4-12% Bis-Tris Gels, ACTIN CST #3700, 1:5000 (M), Goat-anti mouse 680 nm

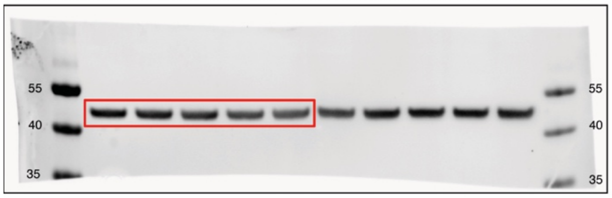

Membrane 2, NuPAGE Novex 4-12% Bis-Tris Gels, t-ERK CST #4695 1:500 (R), Goat-anti Rabbit 800 nm

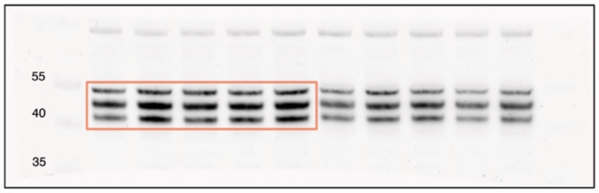

Membrane 2, NuPAGE Novex 4-12% Bis-Tris Gels, Ras Abcam #108602 1:1000 (R), Goat-anti Rabbit 800 nm

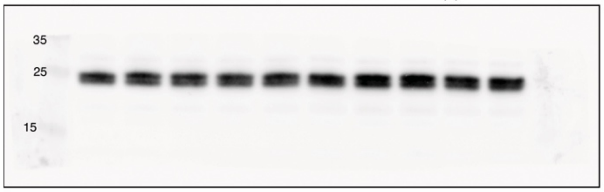

Membrane 3, NuPAGE Novex 4-12% Bis-Tris Gels, p-ERK CST #9101 1:500 (R), Goat-anti Rabbit 800 nm

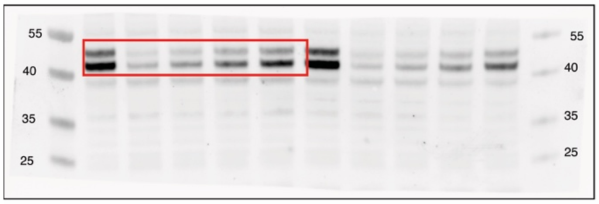

Membrane 4, NuPAGE Novex 12% Bis-Tris Gels, Ras Abcam #108602 1:1000 (R), Goat-anti Rabbit 800 nm

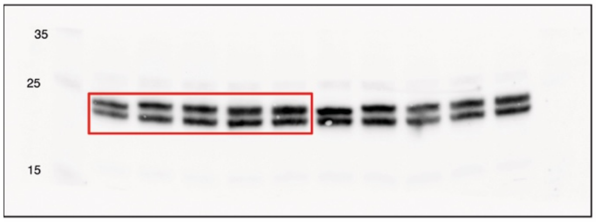

### Source Data for Extended Data Fig. 2c

Membrane 1, Bio-Rad Criterion 4-12% TGX Gels, p-ERK 1:1000 (R) CST #4370, Goat anti-Rabbit

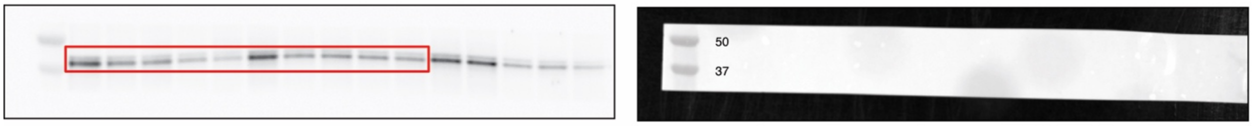

Membrane 2, Bio-Rad Criterion 4-12% TGX Gels, t-ERK 1:1000 (M) CST #9107, Goat anti-Mouse

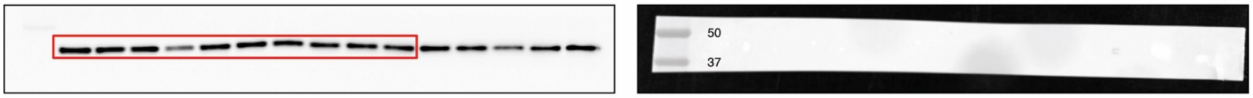

Membrane 3, Bio-Rad Criterion 4-12% TGX Gels, K-Ras 1:1000 (M) Sigma WH0003845M1, Goat anti-Mouse

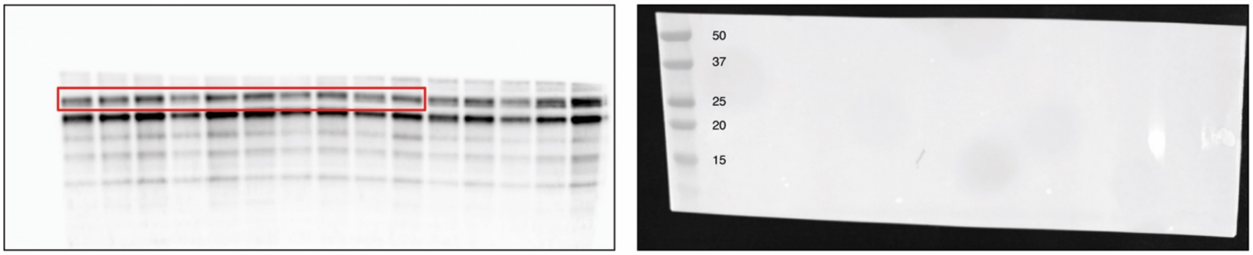

Membrane 4, Bio-Rad Criterion 4-12% TGX Gels, HSP90 1:1000 (R) CST #4874, Goat anti-Rabbit

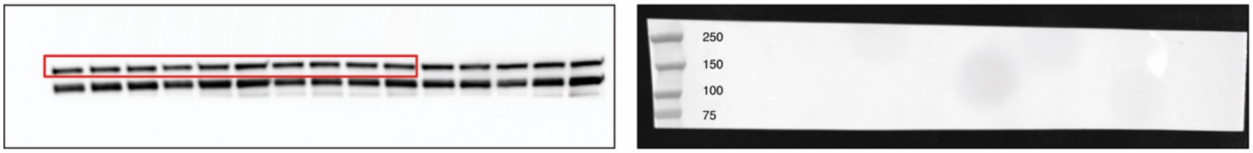

Source Data for Fig. 1e (MOLM-13 TetO–K-Ras(Q61C)) and Extended Data Fig. 2c were derived from the same original blot; the two panels show distinct cropped areas of that blot.

### Source Data for Extended Data Fig. 6b, MOLM-13 TetO-K-Ras(Q61H)

Membrane 1, Bio-Rad Criterion 4-12% TGX Gels, p-ERK 1:1000 (R) CST #4370, Goat anti-Rabbit

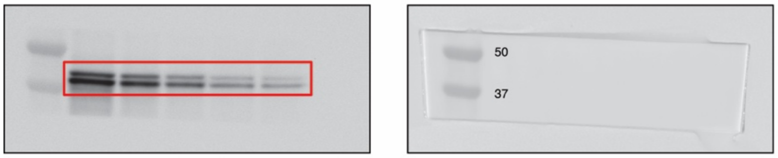

Membrane 2, Bio-Rad Criterion 4-12% TGX Gels, t-ERK 1:1000 (M) CST #9107, Goat anti-Mouse

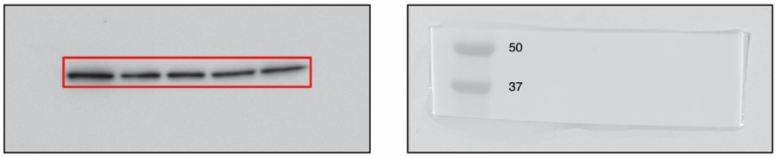

Membrane 3, Bio-Rad Criterion 4-12% TGX Gels, K-Ras 1:1000 (M) Sigma WH0003845M1, Goat anti-Mouse

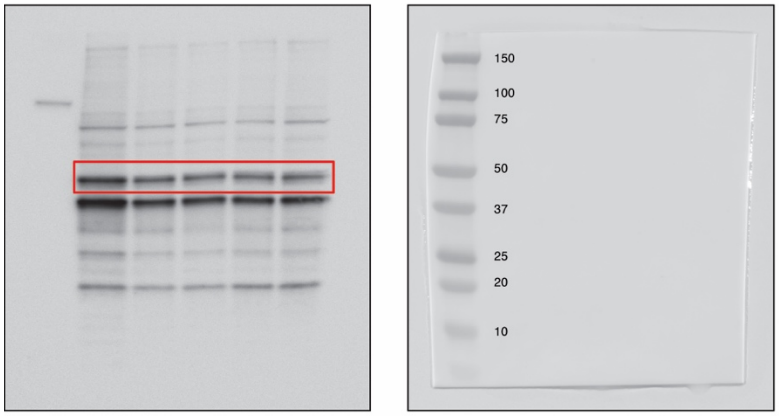

Membrane 4, Bio-Rad Criterion 4-12% TGX Gels, HSP90 1:1000 (R) CST #4874, Goat anti-Rabbit

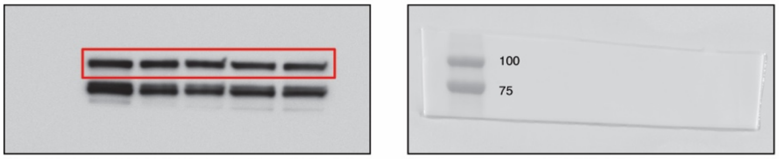

### Source Data for Extended Data Fig. 6b, MOLM-13 TetO-K-Ras(Q61K)

Membrane 1, Bio-Rad Criterion 4-12% TGX Gels, p-ERK 1:1000 (R) CST #4370, Goat anti-Rabbit

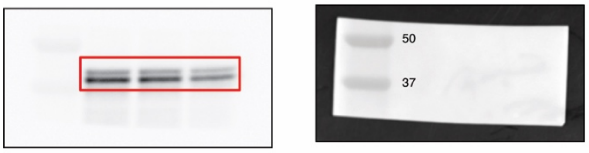

Membrane 2, Bio-Rad Criterion 4-12% TGX Gels, t-ERK 1:1000 (M), Goat anti-Mouse

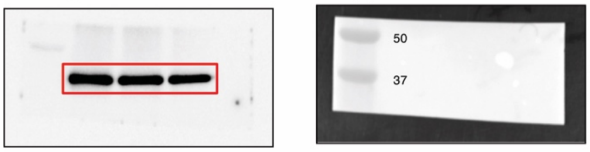

Membrane 3, Bio-Rad Criterion 4-12% TGX Gels, K-Ras 1:1000 (M) Sigma WH0003845M1, Goat anti-Mouse

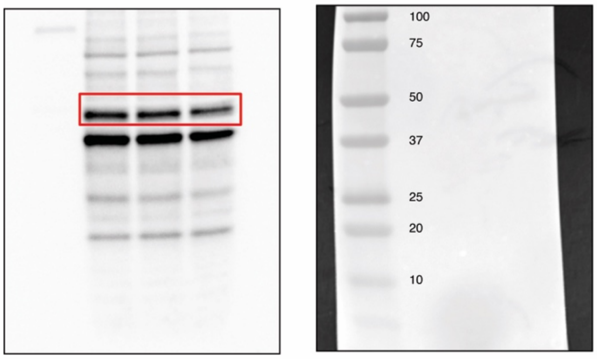

Membrane 4, Bio-Rad Criterion 4-12% TGX Gels, HSP90 1:1000 (R) CST #4874, Goat anti-Rabbit

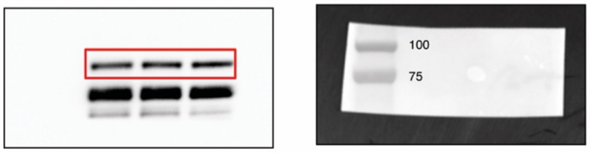

### Supplementary Tables

**Supplementary Table 1. X-ray crystallography data collection and refinement statistics.**

| | H-Ras(Q61K/Q95H) • cmpd. 8 (PDB: 9Z4V) |
|---|---|
| **Data collection** | |
| Space group | H 3 2 |
| Cell dimensions | |
| a, b, c (Å) | 89.23Å 89.23Å 166.57Å |
| $\alpha, \beta, \gamma$ (°) | 90.00 90.00 120.00 |
| Resolution (Å) | 44.72 - 1.53 |
| $R_{merge}$ | 0.068 (0.571) |
| $I / \sigma I$ | 9.5 (2.0) |
| Completeness (%) | 95.9 (95.9) |
| Redundancy | 4.1 (3.6) |
| **Refinement** | |
| Resolution (Å) | 37.64 – 1.65 (1.68-1.65) |
| No. reflections | 29365 (2659) |
| $R_{work}$ / $R_{free}$ | 0.166 / 0.192 |
| Number of non-hydrogen atoms | |
| macromolecules | 1359 |
| ligands | 95 |
| solvent | 180 |
| Average B-factor | |
| macromolecules | 33.02 |
| ligands | 26.94 |
| solvent | 39.18 |
| R.m.s deviations | |
| Bond lengths (Å) | 0.007 |
| Bond angles (°) | 0.92 |

Values in parentheses are for highest-resolution shell

**Supplementary Table 2. List of antibodies**

| Target | Species | Supplier | Identifier | Dilution |
| --- | --- | --- | --- | --- |
| p-ERK (T202/Y204) | Rabbit | Cell Signaling Technology | 9101 | as indicated |
| p-ERK (T202/Y204) | Rabbit | Cell Signaling Technology | 4370 | as indicated |
| ERK | Rabbit | Cell Signaling Technology | 4695 | as indicated |
| ERK | Mouse | Cell Signaling Technology | 9107 | as indicated |
| Pan-Ras | Rabbit | Abcam | 108602 | as indicated |
| Actin | Mouse | Cell Signaling Technology | 3700 | as indicated |
| K-Ras | Mouse | Sigma | WH0003845M1 | as indicated |
| HSP90 | Rabbit | Cell Signaling Technology | 4874 | as indicated |

### Chemical Synthesis

#### General Experiment Procedure

All reactions were performed in oven-dried glassware fitted with rubber septa under a positive pressure of argon unless otherwise noted. Air- and moisture-sensitive liquids were transferred via syringe. Solutions were concentrated by rotary evaporation at or below 40 °C at an appropriate pressure. Purified compounds were further dried under a high vacuum ($10^{-6}$ – $10^{-3}$ bar). Yields refer to purified and spectroscopically pure compounds.

Analytical thinlayer chromatography (TLC) was performed using glass plates pre-coated with silica gel (0.25-mm, 60-Å pore size, 230−400 mesh, Merck KGaA) impregnated with a fluorescent indicator (254 nm). TLC plates were visualized by exposure to ultraviolet light (UV), then were stained by submersion in a 2% aqueous solution of potassium permanganate followed by brief heating via a heat gun.

Flash column chromatography was performed with Teledyne ISCO CombiFlash or CombiFlash EZ Prep chromatography system, employing pre-packed silica gel cartridges (Teledyne ISCO RediSep) or RediSep Prep 30 x 250 mm C18 100 Å, 5 µm, respectively.

For reaction monitoring via LC-MS, 1 µl of the reaction mixture was diluted with 100 µl of a 1:1 mixture acetonitrile:water (v/v). The solution was filtered and 0.5 µl of this diluted solution was injected onto a Waters Acquity UPLC BEH C18 1.7 µm column and eluted with a linear gradient of 5–95% acetonitrile/water (+0.1% formic acid) over 3.0 min. Chromatograms were recorded with a UV detector set at 254 nm and a time-of-flight mass spectrometer (Waters Xevo G2-XS).

#### Solvents and Reagents

Anhydrous solvents were purchased from Acros Organics. All deuterated solvents were purchased from Cambridge Isotope Laboratories (CIL). Unless otherwise specified, all chemical reagents were purchased from Sigma-Aldrich, Ambeed, Fisher Scientific, TCI chemicals, AK Scientific, AstaTech, Combi-Blocks, Enamine, Chemscene, VWR or Advanced ChemBlock. The intermediate amines A1, A2, A3 were obtained through custom synthesis from Shanghai Medicilon Inc.

#### Instrumentation

Proton nuclear magnetic resonance (1H NMR) spectra were recorded on a Bruker Avance III HD instrument (400 MHz). Proton chemical shifts are expressed in parts per million (ppm, δ scale) with the solvent residual peak as the internal standard. For $^1H$ NMR: $CDCl_3$, δ 7.26; $CD_3OD$, δ 3.31.[1] Data are reported as follows: s = singlet, d = doublet, t = triplet, q = quartet, quint = quintet, m = multiplet, br = broad; coupling constants in Hz.

#### Synthesis of 1

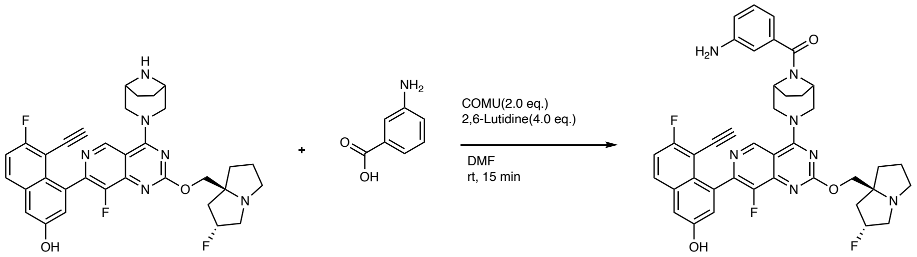

**INTER-1**

In a 20 mL vial, 3-aminobenzoic acid (23 mg, 170 µmol, 2.0 eq.) and COMU (71 mg, 170 µmol, 2.0 eq.) were dissolved in DMF (420 µL). 2,6-lutidine (36 mg, 39 µL, 330 µmol, 4.0 eq.) was added, and the solution was stirred for 15 min at room temperature. Then, MRTX1133 (50 mg, 83 µmol, 1.0 eq.) was added, and the solution was stirred for 15 min until LC-MS indicated full conversion of the starting material. The solution was diluted with 500 µL acetonitrile/water (1:1, v/v) and then purified by reverse-phase HPLC to yield **INTER-1** (17 mg, 24 µmol, 29%) as a yellow solid.

**HRMS**: m/z calcd. for $C_{40}H_{37}F_3N_7O_3^+$ ($[M+H]^+$): 720.2904, found: 720.2915; deviation: 1.5 ppm.

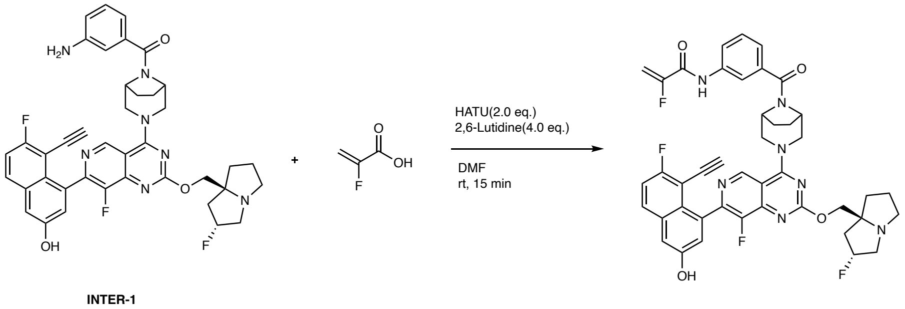

**1**

In a 4 mL vial, 2-fluoroacrylic acid (2.5 mg, 28 µmol, 2.0 eq.) and HATU (10.6 mg, 28 µmol, 2.0 eq.) were dissolved in DMF (450 µL). 2,6-lutidine (6.0 mg, 6.5 µL, 56 µmol, 4.0 eq.) was added, and the solution was stirred for 15 min at room temperature. Then, a solution of **INTER-1** (10.0 mg, 14.0 µmol, 1.0 eq.) in DMF (50 µL) was added, and the solution was stirred for 15 min until LC-MS indicated full conversion of the starting material. The solution was diluted with 500 µL acetonitrile/water (1:1, v/v) and then purified by reverse-phase HPLC to yield **1** (10.2 mg, 13.0 µmol, 93%) as a yellow solid.

**HRMS**: m/z calcd. for $C_{43}H_{38}F_4N_7O_4^+$ ($[M+H]^+$): 792.2916, found: 792.2958; deviation: 5.3 ppm.

**$^1$H NMR** (400 MHz, MeOD) δ 9.13 (s, 1H), 8.11 (s, 1H), 7.80 (d, $J$ = 58.7 Hz, 2H), 7.59 – 7.11 (m, 5H), 5.66 (dd, $J$ = 73.7, 49.4 Hz, 2H), 5.33 (s, 1H), 4.68 (s, 3H), 4.43 (s, 1H), 3.93 (s, 6H), 3.46 (s, 1H), 2.85 – 1.76 (m, 12H).

#### Synthesis of 2

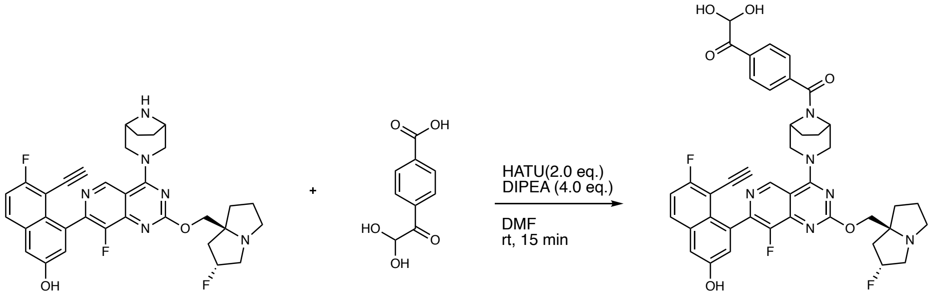

**2**

In a 4 mL vial, 4-(2,2-dihydroxyacetyl)benzoic acid (3.3 mg, 17 µmol, 2.0 eq.) and HATU (6.3 mg, 17 µmol, 2.0 eq.) were dissolved in DMF (450 µL). DIPEA (4.3 mg, 5.8 µL, 33 µmol, 4.0 eq.) was added, and the solution was stirred for 15 min at room temperature. Then, a solution of MRTX1133 (5.0 mg, 8.3 µmol, 1.0 eq.) in DMF (50 µL) was added and the solution was stirred for 15 min until LC-MS indicated full conversion of the starting material. The solution was diluted with 500 µL acetonitrile/water (1:1, v/v) and then purified by reverse-phase HPLC to yield **2** (3.6 mg, 4.7 µmol, 56%) as a yellow solid.

**HRMS**: m/z calcd. for $C_{42}H_{38}F_3N_6O_6^+$ ($[M+H]^+$): 779.2799, found: 779.2823; deviation: 3.1 ppm.

**$^1$H NMR** (400 MHz, MeOD) δ 9.12 (s, 1H), 8.31 – 8.19 (m, 1.5H), 7.88 (dd, $J$ = 9.2, 5.7 Hz, 1H), 7.79 – 7.73 (m, 1.5H), 7.73 – 7.67 (m, 0.5H), 7.67 – 7.59 (m, 0.5H), 7.39 – 7.29 (m, 2H), 7.21 (s, 1H), 5.66 – 5.48 (m, 1H), 5.01 (s, 1H), 4.76 – 4.61 (m, 3H), 4.31 (s, 1H), 4.09 – 3.82 (m, 6H), 3.47 (td, $J$ = 10.7, 5.8 Hz, 1H), 3.35 (d, $J$ = 2.5 Hz, 1H), 2.78 – 2.52 (m, 2H), 2.49 – 2.30 (m, 3H), 2.23 – 2.01 (m, 3H), 1.99 – 1.80 (m, 2H).

#### Synthesis of 3

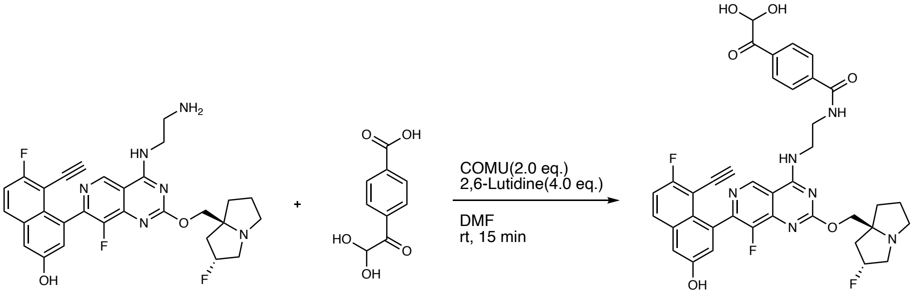

**A1** **3**

In a 4 mL vial, 4-(2,2-dihydroxyacetyl)benzoic acid (3.6 mg, 18 µmol, 2.0 eq.) and COMU (7.8 mg, 18 µmol, 2.0 eq.) were dissolved in DMF (450 µL). 2,6-lutidine (3.9 mg, 4.2 µL, 36 µmol, 4.0 eq.) was added, and the solution was stirred for 15 min at room temperature. Then, a solution of **A1** (5.0 mg, 9.1 µmol, 1.0 eq.) in DMF (50 µL) was added, and the solution was stirred for 15 min until LC-MS indicated full conversion of the starting material. The solution was diluted with 500 µL acetonitrile/water (1:1, v/v) and then purified by reverse-phase HPLC to yield **3** (4.0 mg, 5.5 µmol, 60%) as a yellow solid.

**HRMS**: m/z calcd. for $C_{38}H_{34}F_3N_6O_6^+$ ($[M+H]^+$): 727.2486, found: 727.2471; deviation: –2.1 ppm.

**$^1H$ NMR** (400 MHz, MeOD) δ 9.20 – 9.09 (m, 1H), 8.24 – 8.11 (m, 1), 7.94 – 7.81 (m, 2H), 7.40 – 7.30 (m, 2H), 7.22 (t, *J* = 3.1 Hz), 5.68 – 5.42 (m, 1H), 4.82 – 4.57 (m, 2H), 4.10 – 3.67 (m, 7H), 3.60 – 3.36 (m, 3H), 2.79 – 2.07 (m, 7H).

#### Synthesis of 4

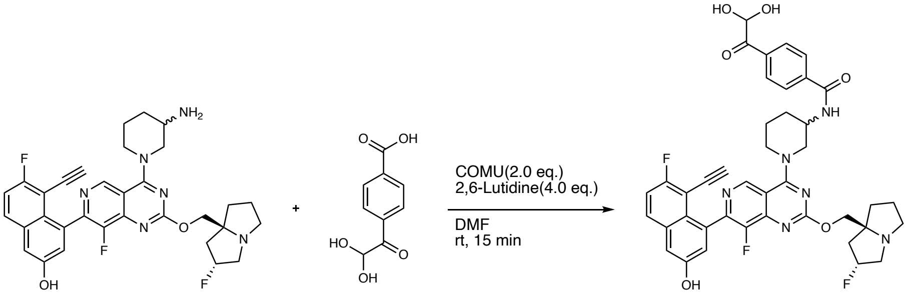

**A2** **4**

In a 4 mL vial, 4-(2,2-dihydroxyacetyl)benzoic acid (3.3 mg, 17 µmol, 2.0 eq.) and COMU (7.3 mg, 17 µmol, 2.0 eq.) were dissolved in DMF (450 µL). 2,6-lutidine (3.6 mg, 3.9 µL, 34 µmol, 4.0 eq.) was added, and the solution was stirred for 15 min at room temperature. Then, a solution of **A2** (5.0 mg, 8.5 µmol, 1.0 eq.) in DMF (50 µL) was added, and the solution was stirred for 15 min until LC-MS indicated full conversion of the starting material. The solution was diluted with 500 µL acetonitrile/water (1:1, v/v) and then purified by reverse-phase HPLC to yield **4** (4.7 mg, 6.2 µmol, 72%) as a yellow solid.

**HRMS**: m/z calcd. for $C_{41}H_{38}F_3N_6O_6^+$ ($[M+H]^+$): 767.2799, found: 767.2813; deviation: 1.8 ppm.

**$^1$H NMR** (400 MHz, MeOD) δ 9.26 – 9.12 (m, 1H), 8.61 (d, *J* = 7.1 Hz, 0.5H), 8.25 – 8.07 (m, 1.5H), 7.98 – 7.75 (m, 2.5H), 7.68 – 7.61 (m, 0.5H), 7.39 – 7.29 (m, 2H), 7.28 – 7.20 (m, 1H), 5.68 – 5.46 (m, 1H), 4.73 – 4.56 (m, 2H), 4.11 – 3.82 (m, 4H), 3.52 – 3.37 (m, 3H), 2.81 – 1.75 (m, 13H).

#### Synthesis of 5

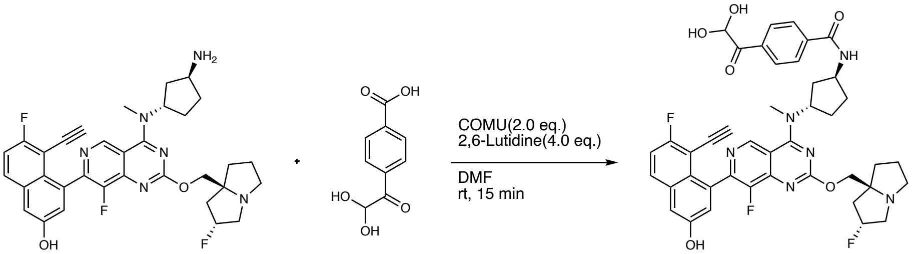

**A3** **5**

In a 4 mL vial, 4-(2,2-dihydroxyacetyl)benzoic acid (3.3 mg, 17 µmol, 2.0 eq.) and COMU (7.1 mg, 17 µmol, 2.0 eq.) were dissolved in DMF (450 µL). 2,6-lutidine (3.6 mg, 3.8 µL, 33 µmol, 4.0 eq.) was added, and the solution was stirred for 15 min at room temperature. Then, a solution of **A3** (5.0 mg, 8.3 µmol, 1.0 eq.) in DMF (50 µL) was added, and the solution was stirred for 15 min until LC-MS indicated full conversion of the starting material. The solution was diluted with 500 µL acetonitrile/water (1:1, v/v) and then purified by reverse-phase HPLC to yield **5** (1.7 mg, 2.2 µmol, 26%) as a yellow solid.

**HRMS**: m/z calcd. for $C_{42}H_{39}F_3N_6O_6^+$ ($[M+H]^+$): 781.2956, found: 781.2953; deviation: -0.4 ppm.

**$^1$H NMR** (400 MHz, MeOD) δ 9.26 – 9.19 (m, 1H), 8.28 – 8.13 (m, 1.5H), 8.00 – 7.92 (m, 1.5H), 7.91 – 7.81 (m, 1.5H), 7.70 – 7.62 (m, 0.5H), 7.41 – 7.30 (m, 2H), 7.26 – 7.21 (m, 1H), 5.65 – 5.43 (m, 1H), 4.76 – 4.53 (m, 3H), 3.99 – 3.78 (m, 3H), 3.58 – 3.41 (m, 6H), 2.66 – 2.50 (m, 2H), 2.43 – 2.21 (m, 7H), 2.17 – 2.02 (m, 2H), 1.97 – 1.83 (m, 1H).

#### Synthesis of A4

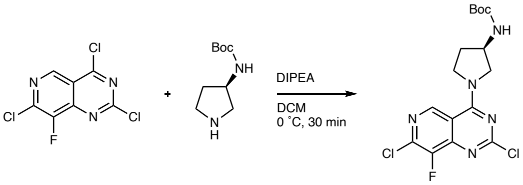

**11**

A 100-mL round-bottom flask equipped with a Teflon-coated magnetic stirring bar was charged 2,4,7-trichloro-8-fluoropyrido[4,3-*d*]pyrimidine (1.26 g, 5.00 mmol) and *tert*-butyl (*R*)-pyrrolidin-3-ylcarbamate (931 mg, 5.00 mmol). DCM (25 mL) and DIPEA (1.74 mL, 10.0 mmol) were added via syringe. The mixture was stirred at 0 ºC for 30 min, until LC-MS indicated complete consumption of starting material. The reaction mixture was concentrated. The residue was purified by flash column chromatography (0–100% EA-hexanes) to yield **11** (1.88 g, 4.67 mmol, 93.4% yield) as a colorless crystalline solid.

**HRMS**: m/z calcd. for $C_{16}H_{18}Cl_2F_1N_5O_2^+$ ($[M+H]^+$): 402.0894, found: 402.0921; deviation: 6.7 ppm.

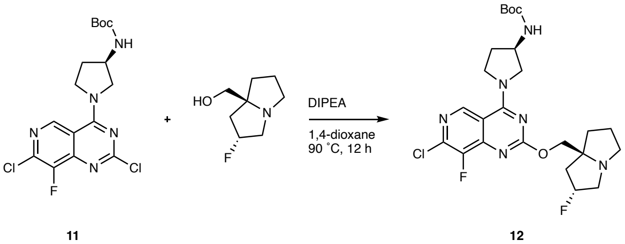

A flame-dried 100-mL round-bottom flask equipped with a Teflon-coated magnetic stirring bar was charged with **11** (1.85 g, 4.60 mmol) and ((2*R*,7a*S*)-2-fluorotetrahydro-1*H*-pyrrolizin-7a(5*H*)-yl)methanol (1830 mg, 11.5 mmol, 2.5 eq.). The flask was sealed with a rubber septum and was evacuated and purged with argon three times, after which anhydrous 1,4-Dioxane (23 mL) and N,N-Diisopropylethylamine (2.0 mL, 11.5 mmol, 2.5 eq.) were added via syringe. The reaction was stirred under an argon atmosphere at 90 ºC for 12 h, at which the conversion of the starting material was assessed via LC-MS. The reaction mixture was concentrated in vacuo. The residue was partitioned between 50 mL of a mixture of 20% MeOH in DCM and 50 mL of water. The aqueous layer was extracted with 20% MeOH in DCM (3 x 50 mL). The combined organic layers were washed with brine (50 mL), dried over $Na_2SO_4$ and filtered. The solvent was evaporated under reduced pressure and the residue purified by flash column chromatography (0–30% MeOH*-DCM, *MeOH contains 2% ammonium hydroxide) to yield **12** (1.11 g, 2.11 mmol, 45.9% yield) as a yellow solid.

**HRMS**: m/z calcd. for $C_{24}H_{32}Cl_1F_2N_6O_3^+$ ($[M+H]^+$): 525.2187, found: 525.2230; deviation: 8.2 ppm.

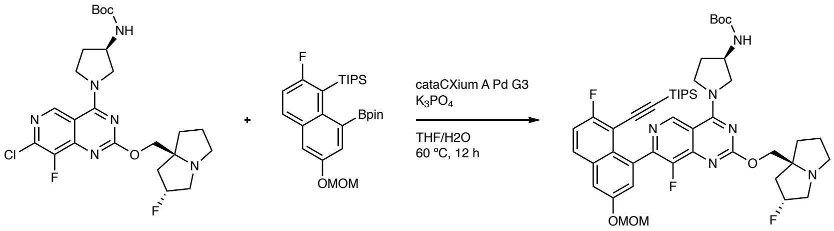

**12** **13**

A flame-dried 100 mL round-bottom flask equipped with a Teflon-coated magnetic stirring bar was charged with **12** (1.11 g, 2.11 mmol, 1.0 eq.) and cataCXium A Pd G3 (154 mg, 211 µmol, 0.1 eq.) and ((2-fluoro-6-(methoxymethoxy)-8-(4,4,5,5-tetramethyl-1,3,2-dioxaborolan-2-yl)naphthalen-1-yl)ethynyl)triisopropylsilane (1.41 g, 2.74 mmol, 1.3 eq.). The flask was sealed with a rubber septum and was evacuated and purged with argon three times, after which anhydrous THF (16 mL) and Tripotassium phosphate (1.5 M, 4.64 mL, 6.96 mmol) were added via syringe. The reaction was stirred at 60 ºC for 12 h, at which the conversion of the starting material was assessed via LC-MS. The reaction mixture was cooled to room temperature and concentrated *in vacuo*. The residue was partitioned between 50 mL of a mixture of 20% MeOH in DCM and 50 mL of saturated sodium bicarbonate solution. The aqueous layer was extracted with 20% MeOH in DCM (3 x 50 mL). The combined organic layers were washed with brine (50 mL), dried over $Na_2SO_4$ and filtered. The solvent was evaporated under reduced pressure and the residue purified by flash column chromatography (0–30% MeOH*-DCM, *MeOH contains 2% ammonium hydroxide) to yield **13** (1.67 g, 1.91 mmol, 90.6% yield) as a yellow solid.

**HRMS**: m/z calcd. for $C_{47}H_{62}F_3N_6O_5Si_1^+$ ($[M+H]^+$): 875.4498, found: 875.4479; deviation: –2.2 ppm.

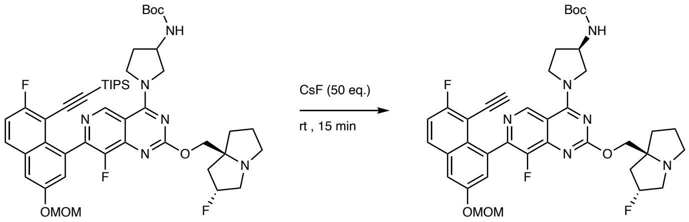

**13** **14**

In a 20 mL borosilicate vial, **13** (100 mg, 0.114 mmol) and cesium fluoride (868 mg, 5.71 mmol, 50 eq.) were resuspended in DMF (0.55 mL) and stirred at room temperature for 15 min. The LC-MS analysis indicated full conversion of the starting material, after which the reaction mixture was filtered, and the organic layer concentrated *in vacuo*. The crude reaction mixture was directly used in the next reaction step without any further purification.

**HRMS**: m/z calcd. for $C_{38}H_{41}F_3N_6O_5^+$ ($[M+H]^+$): 719.3163, found: 719.3185; deviation: 3.1 ppm.

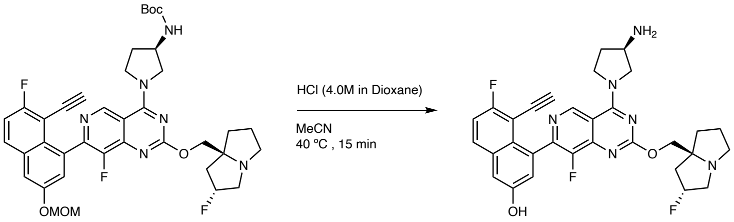

**14** **A4**

The crude mixture from **14** in a 20 mL borosilicate vial was dissolved in MeCN (1 mL). HCl in Dioxane (1 mL, 4 mmol) was added and the reaction stirred at 40 ºC for 15 min. LC-MS indicated full conversion into the desired product. The reaction mixture was concentrated in vacuo, the residue purified by HPLC and the product lyophilized to yield **A4** (39.7 mg, 69.1 µmol, 60.6% yield) as a yellow powder.

**HRMS**: m/z calcd. for $C_{31}H_{30}F_3N_6O_2^+$ ($[M+H]^+$): 575.2377, found: 575.2363; deviation: –2.4 ppm.

**$^1$H NMR** (400 MHz, MeOD) δ 9.26 (d, *J* = 2.0 Hz, 1H), 7.88 (dd, *J* = 9.3, 5.7 Hz, 1H), 7.41 – 7.28 (m, 2H), 7.23 (t, *J* = 2.9 Hz, 1H), 5.57 (dt, *J* = 51.6, 3.7 Hz, 1H), 4.71 (d, *J* = 5.1 Hz, 2H), 4.50 – 4.15 (m, 5H), 4.14 – 3.79 (m, 3H), 3.52 – 3.40 (m, 2H), 2.81 – 2.52 (m, 3H), 2.49 – 2.27 (m, 4H), 2.18 (d, *J* = 8.2 Hz, 1H).

#### Synthesis of 6

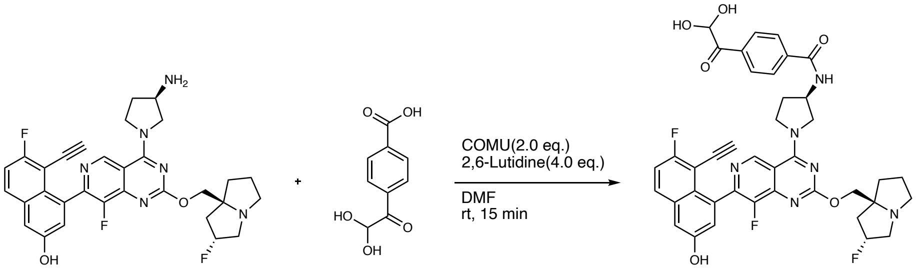

**A4** **6**

In a 4 mL vial, 4-(2,2-dihydroxyacetyl)benzoic acid (3.4 mg, 17 µmol, 2.0 eq.) and COMU (7.5 mg, 17 µmol, 2.0 eq.) were dissolved in DMF (450 µL). 2,6-lutidine (3.7 mg, 4.0 µL, 35 µmol, 4.0 eq.) was added, and the solution was stirred for 15 min at room temperature. Then, a solution of **A4** (5.0 mg, 8.7 µmol, 1.0 eq.) in DMF (50 µL) was added, and the solution was stirred for 15 min until LC-MS indicated full conversion of the starting material. The solution was diluted with 500 µL acetonitrile/water (1:1, v/v) and then purified by reverse-phase HPLC to yield **6** (3.9 mg, 5.1 µmol, 59%) as a yellow solid.

**HRMS**: m/z calcd. for $C_{40}H_{36}F_3N_6O_6^+$ ($[M+H]^+$): 753.2643, found: 753.2647; deviation: 0.5 ppm.

**$^1$H NMR** (400 MHz, MeOD) δ 9.31 (s, 1H), 8.26 – 8.10 (m, 2H), 7.98 (dd, $J$ = 8.3, 3.5 Hz, 1.5H), 7.92 – 7.82 (m, 1H), 7.69 – 7.59 (m, 0.5H), 7.40 – 7.29 (m, 2H), 7.22 (d, $J$ = 2.5 Hz, 1H), 5.68 – 5.46 (m, 1H), 4.76 – 4.70 (m, 1H), 4.65 (dd, $J$ = 12.4, 5.4 Hz, 1H), 4.53 – 4.02 (m, 5H), 4.02 – 3.82 (m, 3H), 3.52 – 3.41 (m, 1H), 2.77 – 2.28 (m, 8H), 2.15 (s, 1H).

#### Synthesis of A5

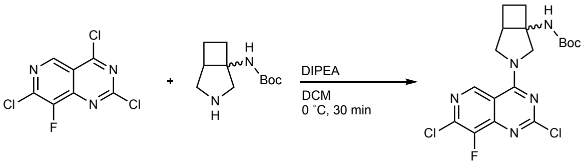

**15**

A 100-mL round-bottom flask equipped with a Teflon-coated magnetic stirring bar was charged 2,4,7-trichloro-8-fluoro-pyrido[4,3-d]pyrimidine (0.59 g, 2.4 mmol, 1.0 eq.) and *tert*-butyl (3-azabicyclo[3.2.0]heptan-1-yl)carbamate (500 mg, 2.4 mmol, 1.0 eq.). DCM (11.8 mL) and DIPEA (0.82 mL, 4.8 mmol, 2.0 eq.) were added via syringe. The mixture was stirred at 0 ºC for 30 min, until LC-MS indicated complete consumption of starting material. The reaction mixture was concentrated and directly used in the next step without any further purification.

**HRMS**: m/z calcd. for $C_{18}H_{21}Cl_2F_1N_5O_2^+$ ($[M+H]^+$): 428.1051, found: 428.1087; deviation: 8.4 ppm.

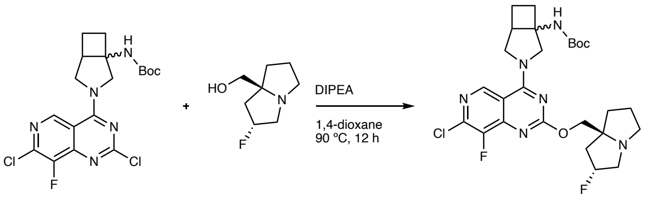

**15** **16**

A 20 mL borosilicate vial equipped with a Teflon-coated magnetic stirring bar was charged with crude **15** (assume 1.01 g, 2.36 mmol) and ((2*R*,7a*S*)-2-fluorotetrahydro-1*H*-pyrrolizin-7a(5*H*)-yl)methanol (1120 mg, 7.07 mmol, 3.0 eq.). The flask was sealed with a rubber septum and was evacuated and purged with argon three times, after which anhydrous 1,4-Dioxane (11.7 mL) and N,N-Diisopropylethylamine (1.2 mL, 7.1 mmol, 3.0 eq.) were added via syringe. The reaction was stirred under an argon atmosphere at 90 ºC for 12 h, at which the conversion of the starting material was assessed via LC-MS. The reaction mixture was concentrated in vacuo. The residue was partitioned between 50 mL of a mixture of 20% MeOH in DCM and 50 mL of water. The aqueous layer was extracted with 20% MeOH in DCM (3 x 50 mL). The combined organic layers were washed with brine (50 mL), dried over $Na_2SO_4$ and filtered. The solvent was evaporated under reduced pressure and the residue purified by flash column chromatography (0–30% MeOH*-DCM, *MeOH contains 2% ammonium hydroxide) to yield **16** (670 mg, 1.22 mmol, 51.7% yield) as a yellow solid.

**HRMS**: m/z calcd. for $C_{26}H_{34}Cl_1F_2N_6O_3^+$ ($[M+H]^+$): 551.2343, found: 551.2352; deviation: 1.6 ppm.

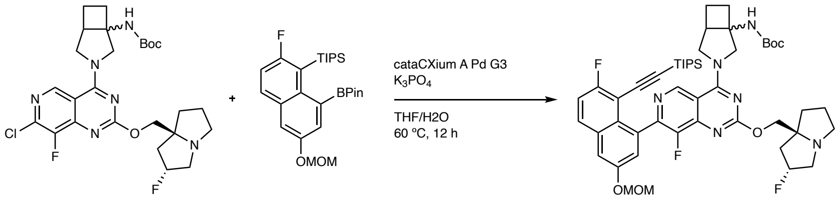

**16** **17**

A 20 mL borosilicate vial equipped with a Teflon-coated magnetic stirring bar was charged with **16** (660 mg, 1.20 mmol, 1.0 eq.) and cataCXium A Pd G3 (87.1 mg, 0.120 mmol, 0.1 eq.) and ((2-fluoro-6-(methoxymethoxy)-8-(4,4,5,5-tetramethyl-1,3,2-dioxaborolan-2-yl)naphthalen-1-yl)ethynyl)triisopropylsilane (798 mg, 1.56 mmol, 1.3 eq.). The vial was sealed with a rubber septum and was evacuated and purged with argon three times, after which anhydrous THF (9.2 mL) and tripotassium phosphate solution (1.5 M in $H_2O$, 2.6 mL, 4.0 mmol) were added via syringe. The reaction was stirred at 60 ºC for 12 h, at which the conversion of the starting material was assessed via LC-MS. The reaction mixture was cooled to room temperature and concentrated in vacuo. The residue was partitioned between 50 mL of a mixture of 20% MeOH in DCM and 50 mL of saturated sodium bicarbonate solution. The aqueous layer was extracted with 20% MeOH in DCM (3 x 50 mL). The combined organic layers were washed with brine (50 mL), dried over $Na_2SO_4$ and filtered. The solvent was evaporated under reduced pressure and the residue purified by flash column chromatography (0–30% MeOH*-DCM, *MeOH contains 2% ammonium hydroxide) to yield **17** (505 mg, 0.560 mmol, 46.8% yield) as a yellow solid.

**HRMS**: m/z calcd. for $C_{49}H_{64}F_3N_6O_5Si_1^+$ ($[M+H]^+$): 901.4654, found: 901.4679; deviation: 2.8 ppm.

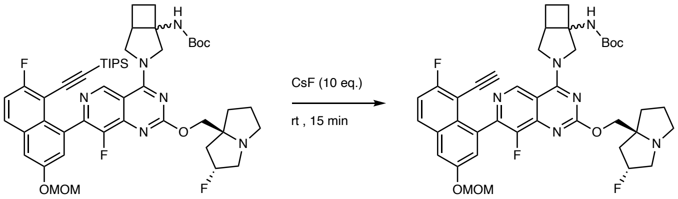

**17** **18**

In a 20 mL borosilicate vial, **17** (450 mg, 0.499 mmol, 1.0 eq.) and cesium fluoride (758 mg, 4.99 mmol, 10 eq.) were resuspended in DMF (2.5 mL) and stirred at room temperature for 15 min after which LC-MS indicated full conversion of the starting material. The reaction mixture was filtered, and the organic layer concentrated in vacuo. The crude reaction mixture was directly used in the next reaction step without any further purification.

**HRMS**: m/z calcd. for $C_{40}H_{44}F_3N_6O_5^+$ ($[M+H]^+$): 745.3320, found: 745.3361; deviation: 5.5 ppm.

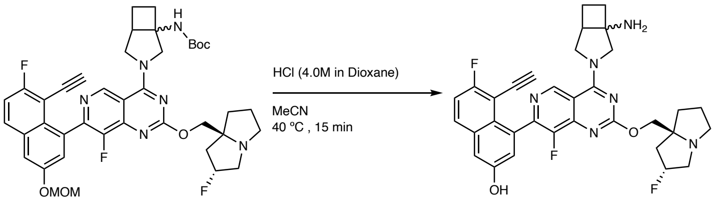

**18** **19**

MeCN (1.5 mL) and HCl in Dioxane (4.0 M, 1.5 mL, 6.0 mmol) were added to crude **18** via syringe. The mixture was stirred at 40 ºC for 15 min, until LC-MS indicated complete consumption of starting material. The reaction mixture was concentrated in vacuo. The residue was purified by HPLC and lyophilized to yield **19** (130 mg, 0.216 mmol, 43.4% yield) as a yellow powder.

**HRMS**: m/z calcd. for $C_{33}H_{32}F_3N_6O_2^+$ ($[M+H]^+$): 601.2533, found: 601.2552; deviation: 3.2 ppm.

**$^1$H NMR** (400 MHz, MeOD) δ 9.31 – 9.26 (m, 1H), 7.89 (dd, J = 9.1, 5.7 Hz, 1H), 7.42 – 7.30 (m, 2H), 7.24 (dd, J = 4.6, 2.6 Hz, 1H), 5.71 – 5.42 (m, 1H), 4.82 – 4.67 (m, 3H), 4.49 – 4.24 (m, 3H), 4.15 – 3.80 (m, 3H), 3.53 – 3.32 (m, 3H), 2.78 – 2.28 (m, 8H), 2.19 (s, 1H), 1.97 – 1.84 (m, 1H).

#### Synthesis of 7

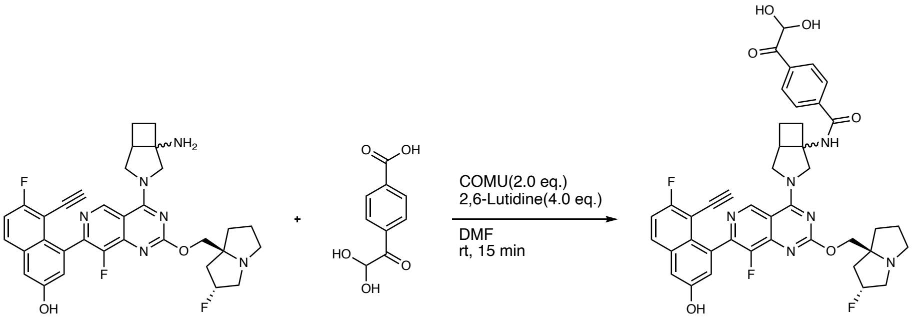

**A5** **7**

In a 4 mL vial, 4-(2,2-dihydroxyacetyl)benzoic acid (13.1 mg, 67 µmol, 2.0 eq.) and COMU (28.5 mg, 67 µmol, 2.0 eq.) were dissolved in DMF (400 µL). 2,6-lutidine (14.3 mg, 15.4 µL, 133 µmol, 4.0 eq.) was added, and the solution was stirred for 15 min at room temperature. Then, a solution of **A5** (20.0 mg, 33.3 µmol, 1.0 eq.) in DMF (100 µL) was added, and the solution was stirred for 15 min until LC-MS indicated full conversion of the starting material. The solution was diluted with 500 µL acetonitrile/water (1:1, v/v) and then purified by reverse-phase HPLC to yield **7** (8.3 mg, 10.7 µmol, 32%) as a yellow solid.

**HRMS**: m/z calcd. for $C_{42}H_{38}F_3N_6O_6^+$ ($[M+H]^+$): 779.2799, found: 779.2823; deviation: 3.1 ppm.

**$^1$H NMR** (400 MHz, MeOD) δ 9.37 – 9.33 (m, 1H), 8.25 – 8.13 (m, 1.5H), 7.96 (dd, *J* = 8.5, 3.0 Hz, 1H), 7.93 – 7.55 (m, 2.5H), 7.41 – 7.29 (m, 2H), 7.25 (dd, *J* = 6.6, 2.6 Hz, 1H), 5.72 – 5.44 (m, 1H), 4.81 – 4.47 (m, 4H), 4.37 (q, *J* = 7.1 Hz, 2H), 4.11 – 3.82 (m, 3H), 3.51 – 3.37 (m, 2H), 2.78 – 2.28 (m, 8H), 2.17 (s, 1H), 1.85 (q, *J* = 9.5 Hz, 1H), 1.36 (t, *J* = 7.1 Hz, 1H).

#### Synthesis of 8

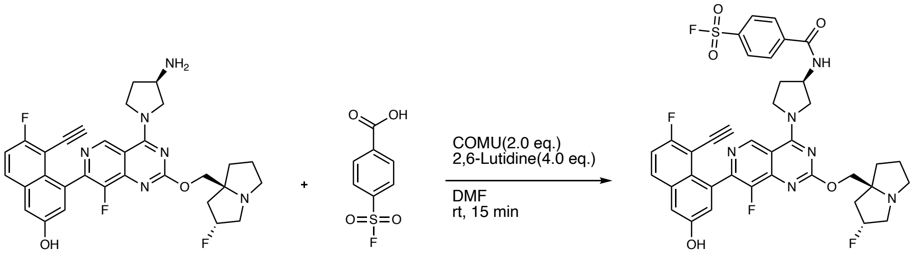

**A4** **8**

In a 4 mL vial, 4-(fluorosulfonyl)benzoic acid (3.6 mg, 17 µmol, 2.0 eq.) and COMU (7.5 mg, 17 µmol, 2.0 eq.) were dissolved in DMF (450 µL). 2,6-lutidine (3.7 mg, 4.0 µL, 35 µmol, 4.0 eq.) was added, and the solution was stirred for 15 min at room temperature. Then, a solution of amine **A4** (5.0 mg, 8.7 µmol, 1.0 eq.) in DMF (50 µL) was added and the solution was stirred for 15 min until LC-MS indicated full conversion of the starting material. The solution was diluted with 500 µL acetonitrile/water (1:1, v/v) and then purified by reverse-phase HPLC to yield **8** (2.4 mg, 3.2 µmol, 36%) as a yellow solid.

**HRMS**: m/z calcd. for $C_{38}H_{33}F_4N_6O_5S_1^+$ ($[M+H]^+$): 761.2164, found: 761.2196; deviation: 4.2 ppm.

**$^1H$ NMR** (400 MHz, MeOD) δ 9.32 (s, 1H), 8.23 – 8.13 (m, 4H), 7.88 (dd, *J* = 9.2, 5.7 Hz, 1H), 7.40 – 7.30 (m, 2H), 7.23 (t, *J* = 2.3 Hz, 1H), 5.57 (d, *J* = 52.1 Hz, 1H), 4.79 – 4.62 (m, 2H), 4.51 – 4.02 (m, 5H), 4.00 – 3.81 (m, 3H), 3.53 – 3.42 (m, 1H), 2.77 – 2.26 (m, 8H), 2.16 (s, 1H).

#### Synthesis of 9

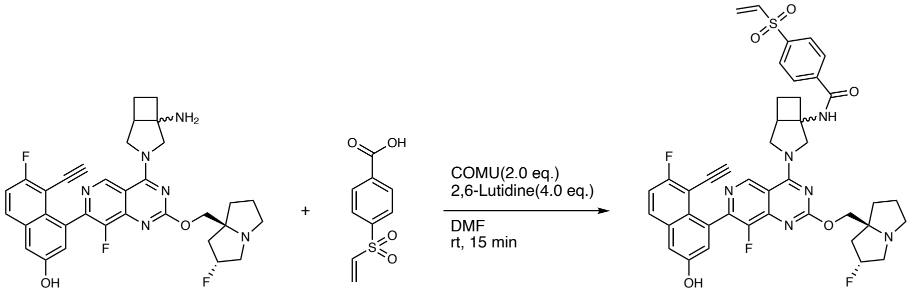

**A5** **9**

In a 4 mL vial, 4-(vinylsulfonyl)benzoic acid (14.1 mg, 67 µmol, 2.0 eq.) and COMU (28.5 mg, 67 µmol, 2.0 eq.) were dissolved in DMF (400 µL). 2,6-lutidine (14.3 mg, 15.4 µL, 133 µmol, 4.0 eq.) was added, and the solution was stirred for 15 min at room temperature. Then, a solution of amine **A5** (20.0 mg, 33.3 µmol, 1.0 eq.) in DMF (100 µL) was added, and the solution was stirred for 15 min until LC-MS indicated full conversion of the starting material. The solution was diluted with 500 µL acetonitrile/water (1:1, v/v) and then purified by reverse-phase HPLC to yield **9** (14.3 mg, 17.9 µmol, 54%) as a yellow solid.

**HRMS**: m/z calcd. for $C_{42}H_{38}F_3N_6O_5S_1^+$ ($[M+H]^+$): 795.2571, found: 795.2572; deviation: 0.1 ppm.

**$^1H$ NMR** (400 MHz, MeOD) δ 9.35 (d, *J* = 5.8 Hz, 1H), 8.05 (d, *J* = 8.5 Hz, 2H), 7.99 (d, *J* = 8.3 Hz, 2H), 7.88 (ddd, *J* = 9.2, 5.7, 1.5 Hz, 1H), 7.43 – 7.29 (m, 2H), 7.26 (dd, *J* = 7.4, 2.3 Hz, 1H), 6.93 (dd, *J* = 16.5, 9.9 Hz, 1H), 6.46 (d, *J* = 16.5 Hz, 1H), 6.19 (d, *J* = 9.9 Hz, 1H), 5.57 (dd, *J* = 51.7, 3.9 Hz, 1H), 4.82 – 4.65 (m, 3H), 4.52 (s, 2H), 4.35 (dd, *J* = 13.5, 6.7 Hz, 1H), 4.14 – 3.78 (m, 3H), 3.52 – 3.40 (m, 3H), 2.82 – 2.27 (m, 8H), 2.18 (s, 1H), 1.91 – 1.75 (m, 1H)

#### Synthesis of 10

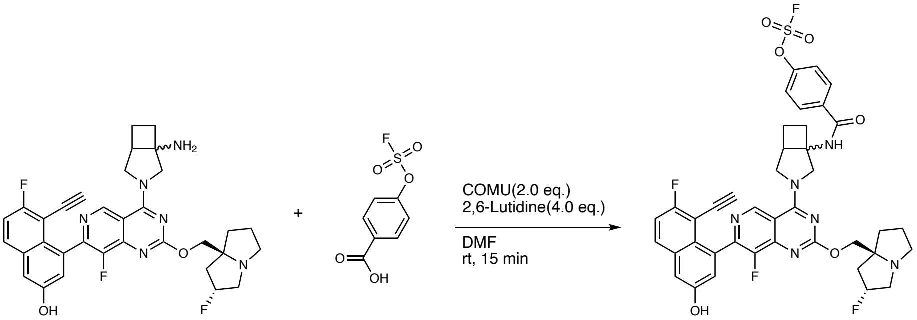

**A5**

**10**

In a 4 mL vial, 4-((fluorosulfonyl)oxy)benzoic acid (7.3 mg, 33 µmol, 2.0 eq.) and COMU (14.3 mg, 33 µmol, 2.0 eq.) were dissolved in DMF (450 µL). 2,6-lutidine (7.1 mg, 7.7 µL, 67 µmol, 4.0 eq.) was added, and the solution was stirred for 15 min at room temperature. Then, a solution of amine **A5** (20.0 mg, 33.3 µmol, 1.0 eq.) in DMF (100 µL) was added, and the solution was stirred for 15 min until LC-MS indicated full conversion of the starting material. The solution was diluted with 500 µL acetonitrile/water (1:1, v/v) and then purified by reverse-phase HPLC to yield **10** (6.1 mg, 7.5 µmol, 45%) as a yellow solid.

**HRMS**: m/z calcd. for $C_{40}H_{35}F_4N_6O_6S^+$ ($[M+H]^+$): 803.2269, found: 803.2292; deviation: 2.9 ppm.

**$^1H$ NMR** (400 MHz, MeOD) δ 9.37 (d, *J* = 5.2 Hz, 1H), 8.06 (d, *J* = 8.5 Hz, 2H), 7.91 (dd, *J* = 9.1, 5.7 Hz, 1H), 7.60 (d, *J* = 8.5 Hz, 2H), 7.44 – 7.33 (m, 2H), 7.27 (dd, *J* = 6.3, 2.6 Hz, 1H), 5.59 (d, *J* = 51.7 Hz, 1H), 4.83 – 4.65 (m, 3H), 4.53 (s, 1H), 4.36 (d, *J* = 11.5 Hz, 1H), 4.14 – 3.81 (m, 3H), 3.54 – 3.40 (m, 3H), 2.80 – 2.31 (m, 9H), 2.19 (s, 1H), 1.93 – 1.78 (m, 1H).

#### Synthesis of Si-1

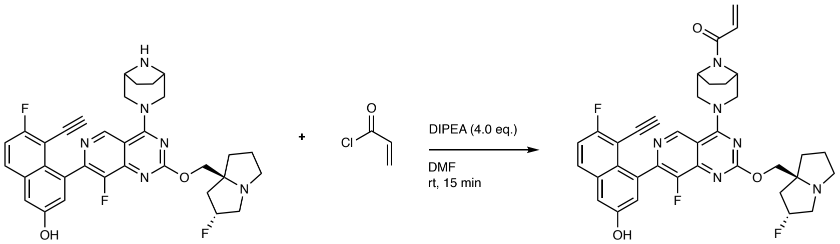

**Si-1**

In a 4 mL vial, MRTX1133 (5 mg, 8.3 µmol, 1.0 eq.) was dissolved in DMF (500 µL), to which DIPEA (4.3 mg, 33 µmol, 5.8 µL, 4.0 eq.) and acryloyl chloride (1.5 mg, 17 µmol, 1.3 µL, 2.0 eq.) were added. The solution was stirred for 15 min until LC-MS indicated full conversion of the starting material. The solution was diluted with 500 µL acetonitrile/water (1:1, v/v) and then purified by reverse-phase HPLC to yield **SI-1** (3.1 mg, 4.7 µmol, 56%) as a yellow solid.

**HRMS**: m/z calcd. for $C_{40}H_{37}F_3N_7O_3^+$ ($[M+H]^+$): 720.2904, found: 720.2915; deviation: 1.5 ppm.

**$^1H$ NMR** (400 MHz, MeOD) δ 9.11 (s, 1H), 7.88 (dd, *J* = 9.1, 5.7 Hz, 1H), 7.41 – 7.30 (m, 2H), 7.22 (s, 1H), 6.82 (dd, *J* = 16.7, 10.5 Hz, 1H), 6.40 (dd, *J* = 16.8, 1.9 Hz, 1H), 5.87 (dd, *J* = 10.5, 1.9 Hz, 1H), 5.58 (d, *J* = 51.9 Hz, 1H), 4.87 – 4.62 (m, 6H), 4.10 – 3.70 (m, 5H), 3.53 – 3.43 (m, 1H), 3.38 – 3.33 (m, 1H), 2.80 – 2.53 (m, 2H), 2.53 – 2.29 (m, 3H), 2.25 – 2.06 (m, 2H), 2.06 – 1.85 (m, 3H).

#### $^1H$ NMR of 1

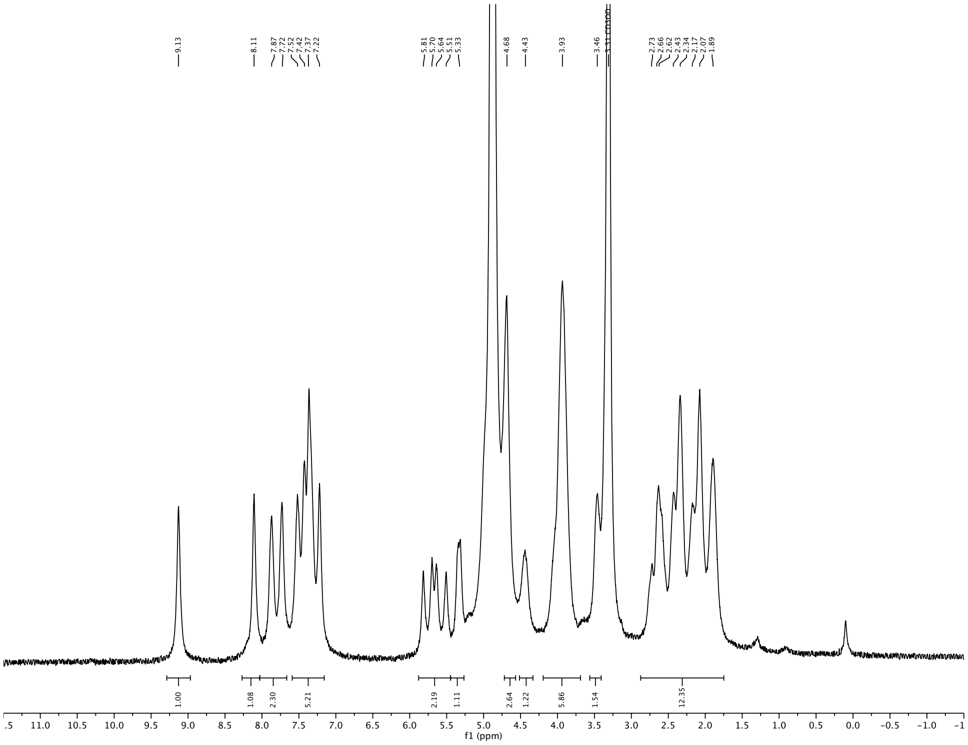

#### $^1H$ NMR of 2

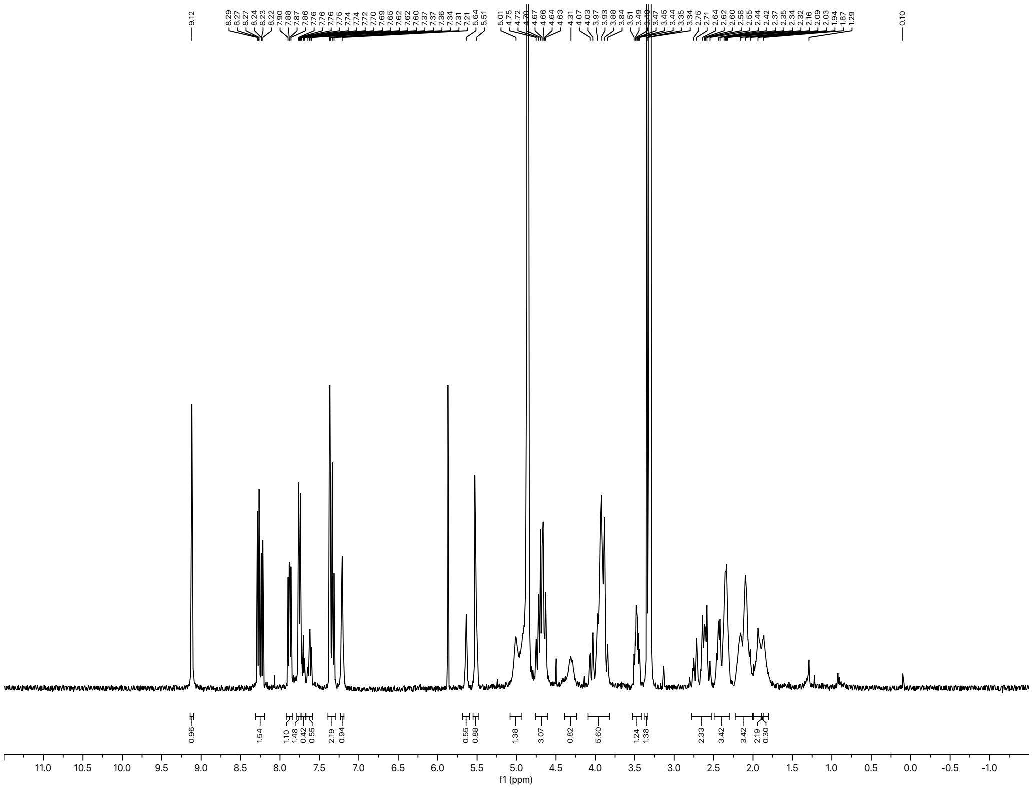

#### $^{1}H$ NMR of 3

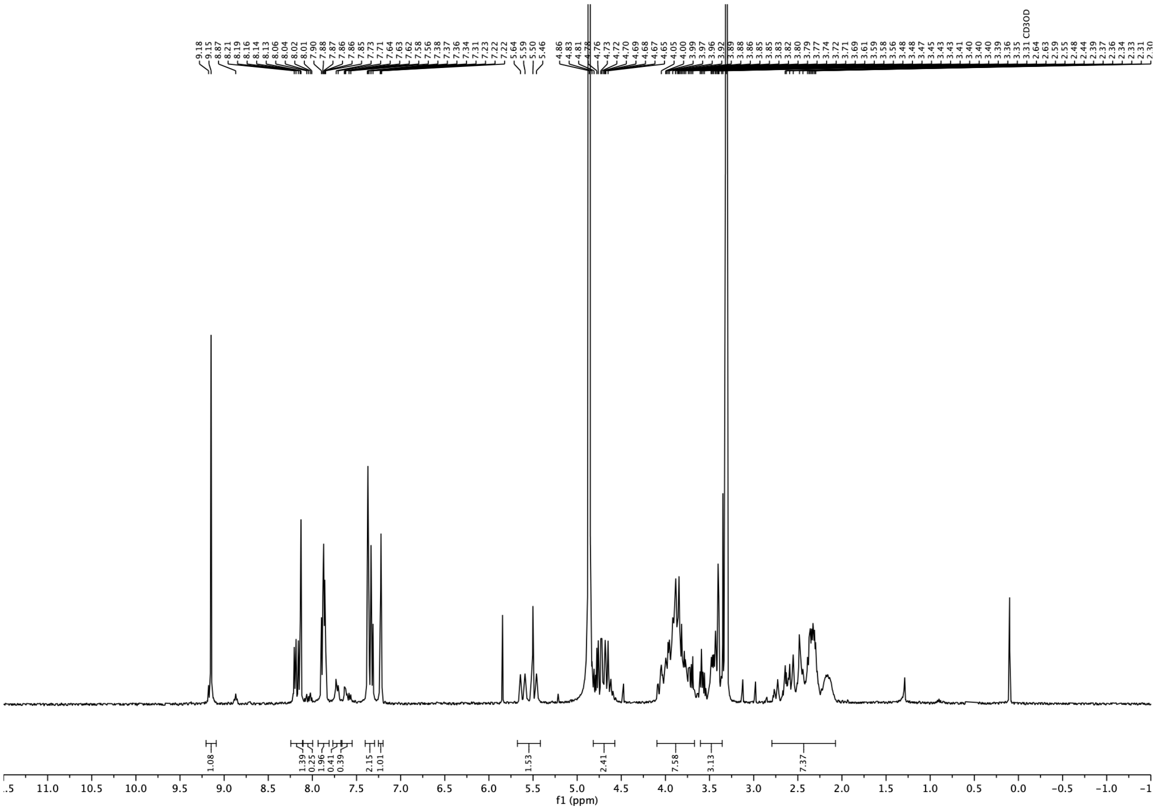

#### $^{1}H$ NMR of 4

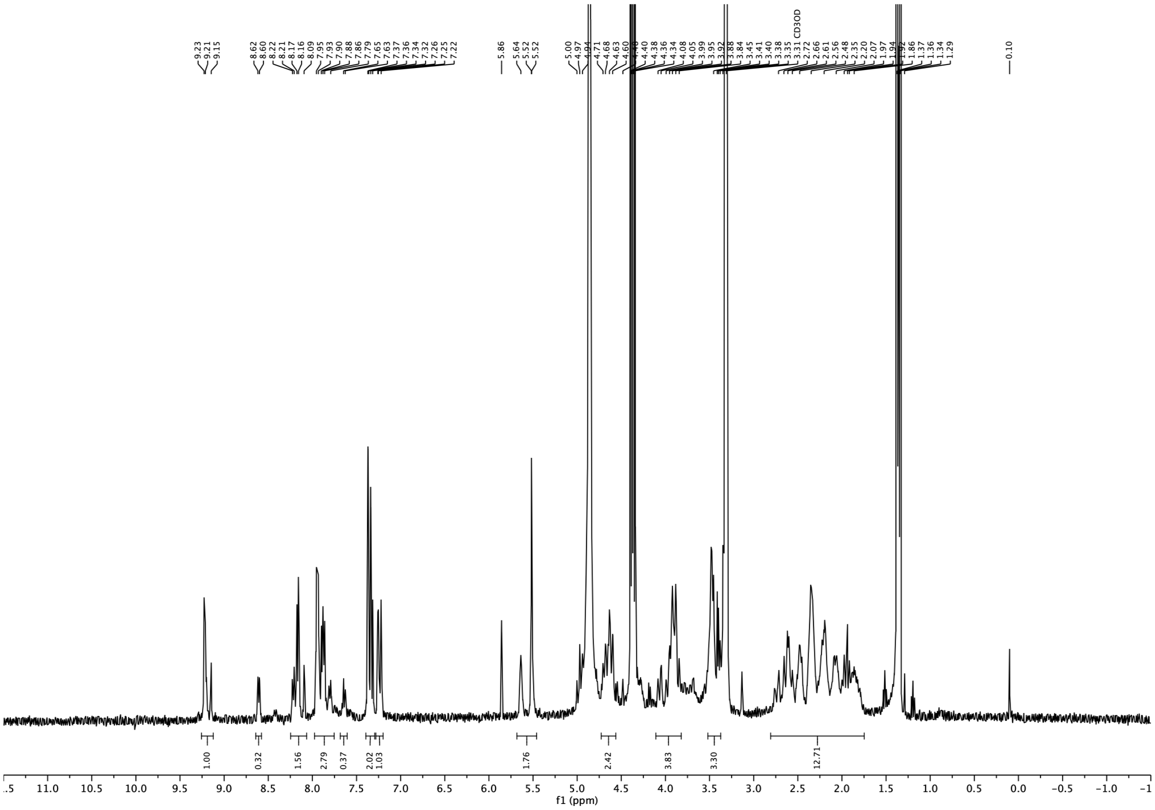

#### $^1H$ NMR of 5

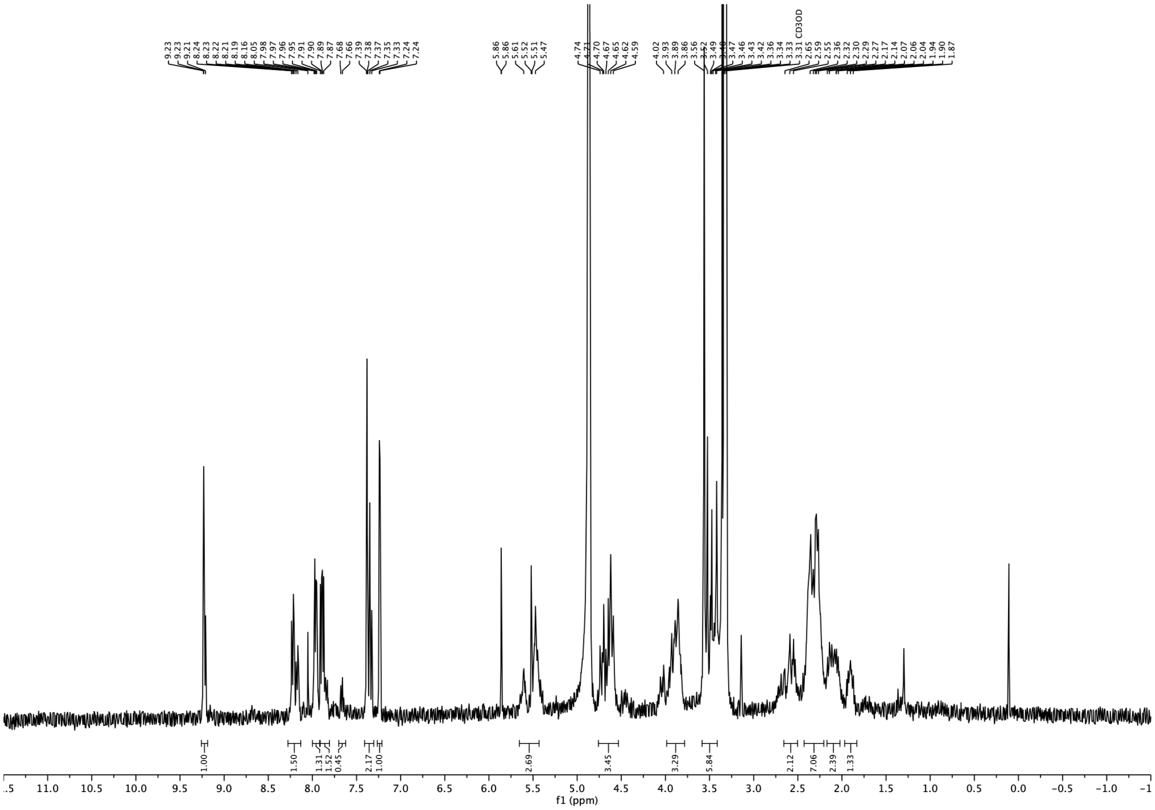

#### $^1H$ NMR of 6

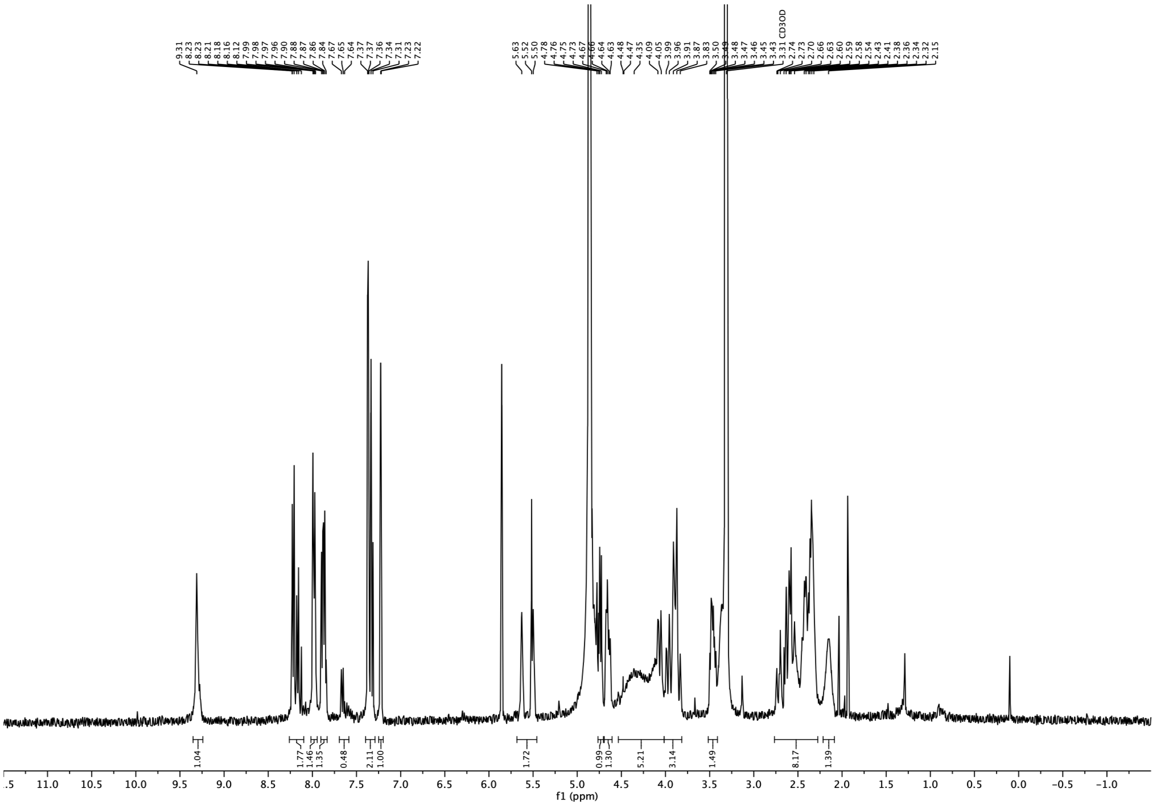

#### $^1H$ NMR of 7

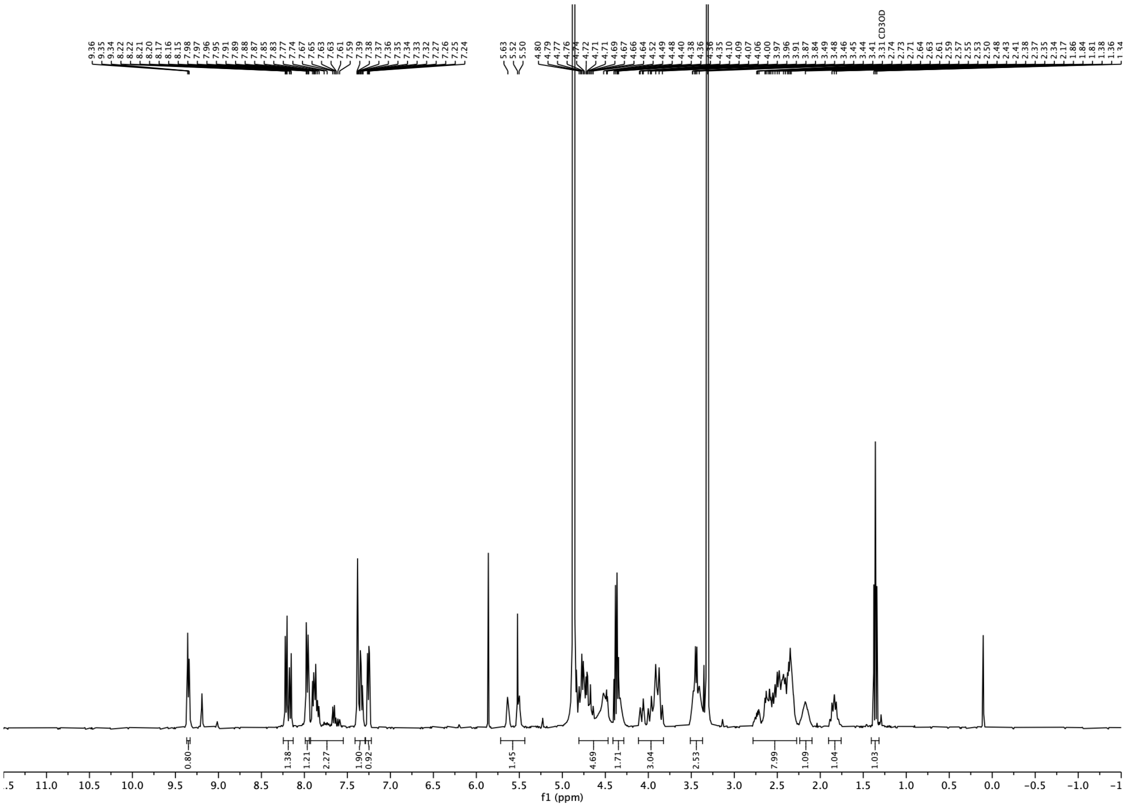

#### $^1H$ NMR of 8

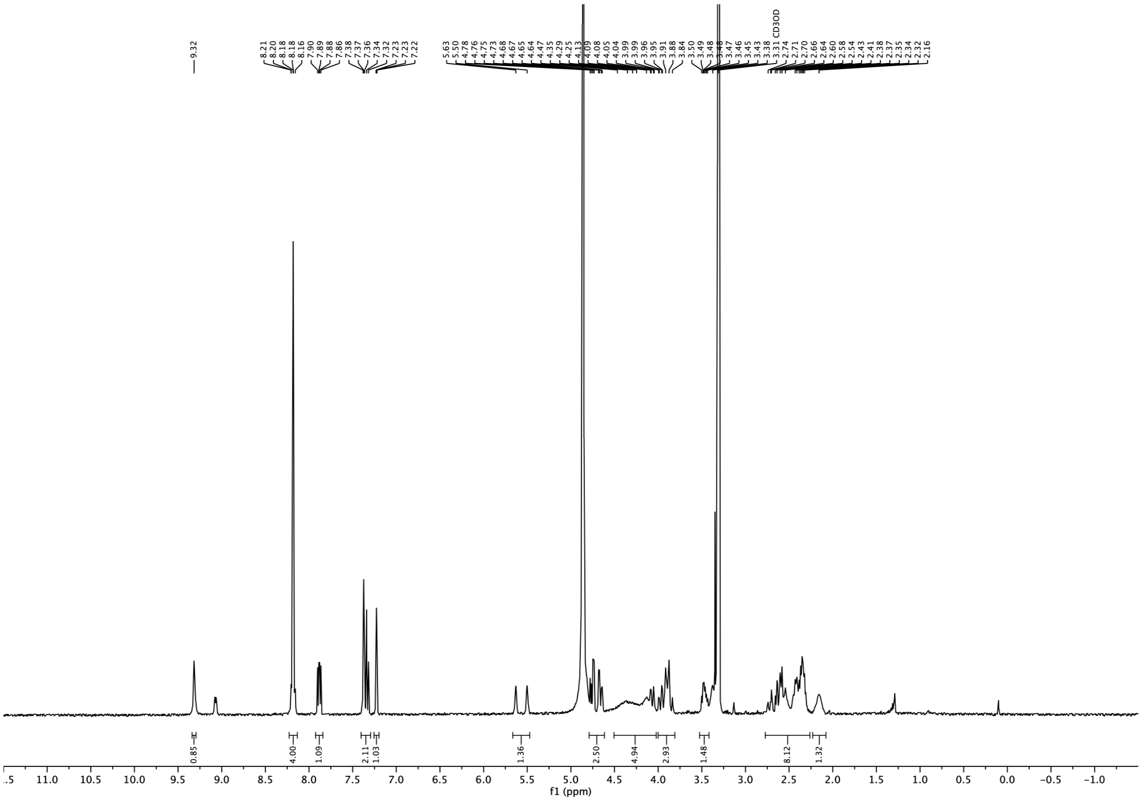

#### $^1H$ NMR of 9

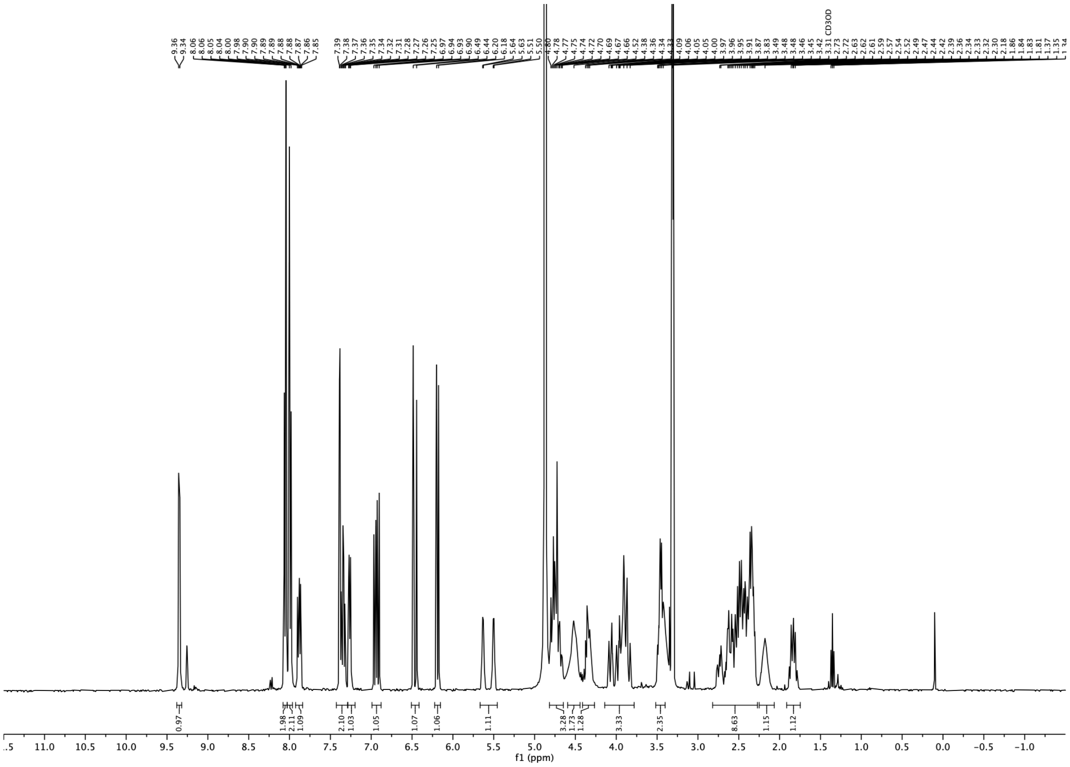

#### $^1H$ NMR of 10

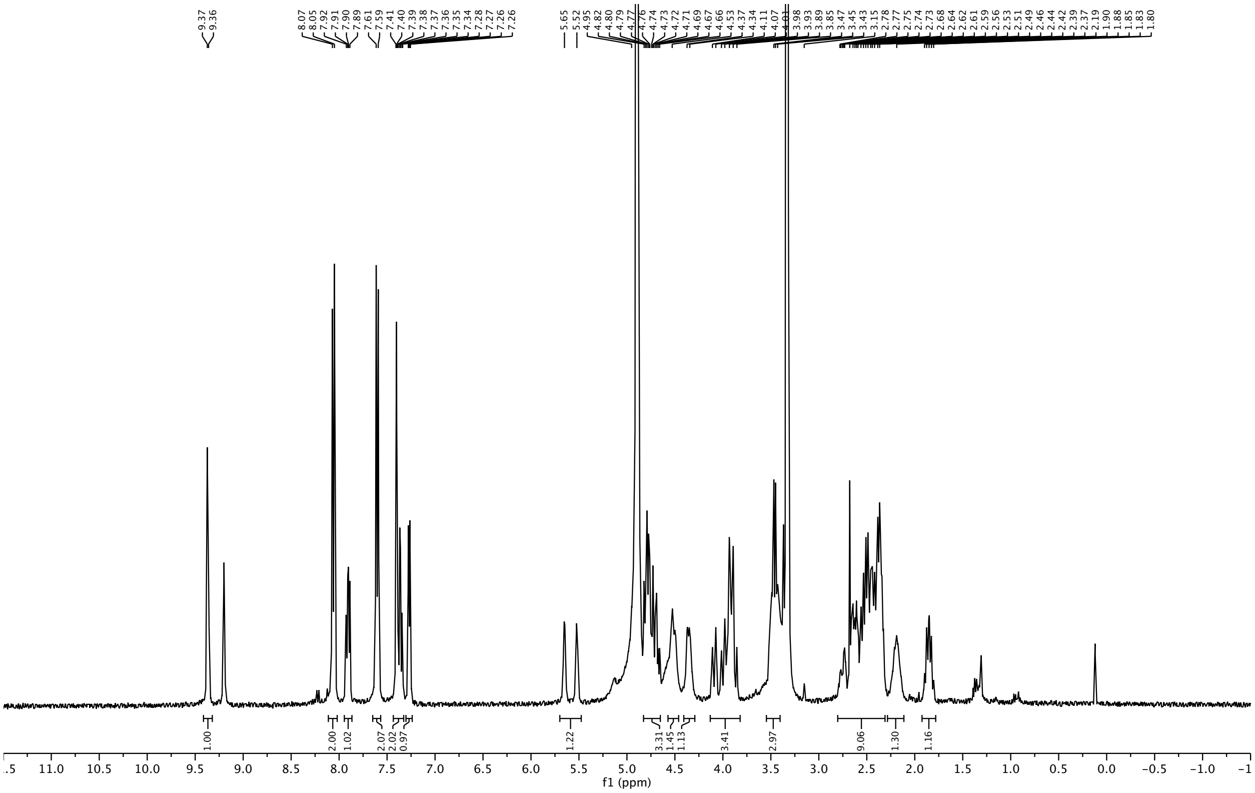

#### $^1$H NMR of A4

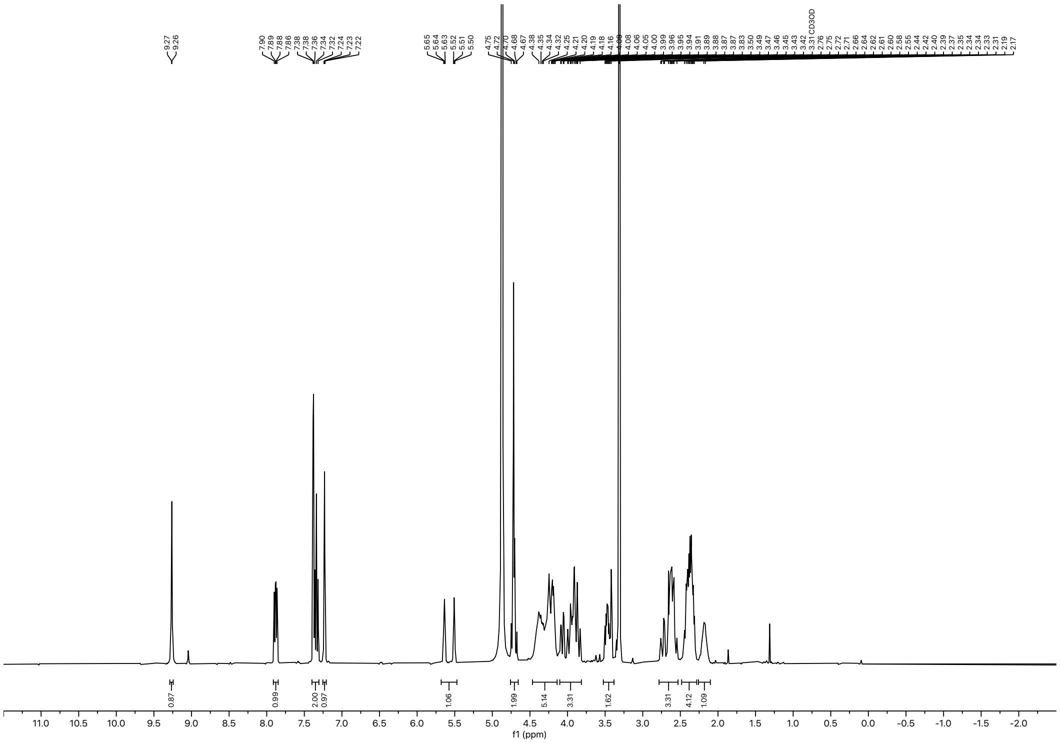

#### $^1$H NMR of A5

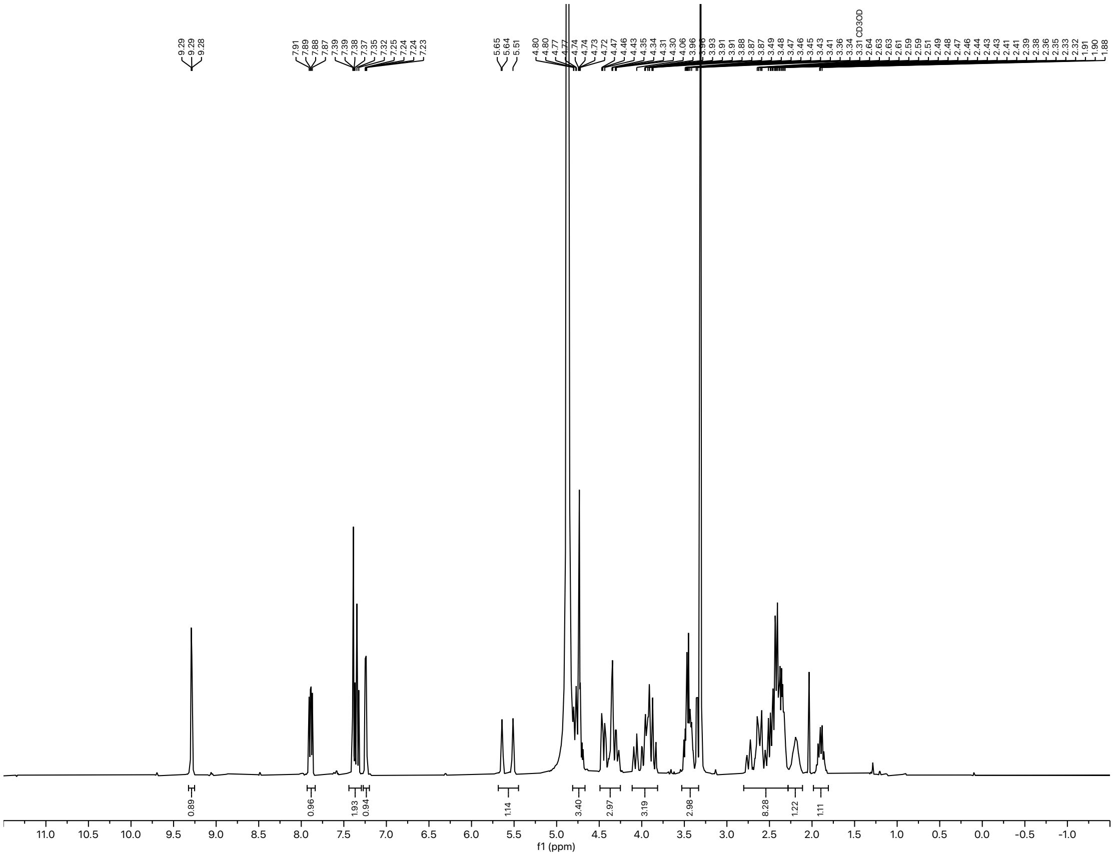

### $^1H$ NMR of Si-1

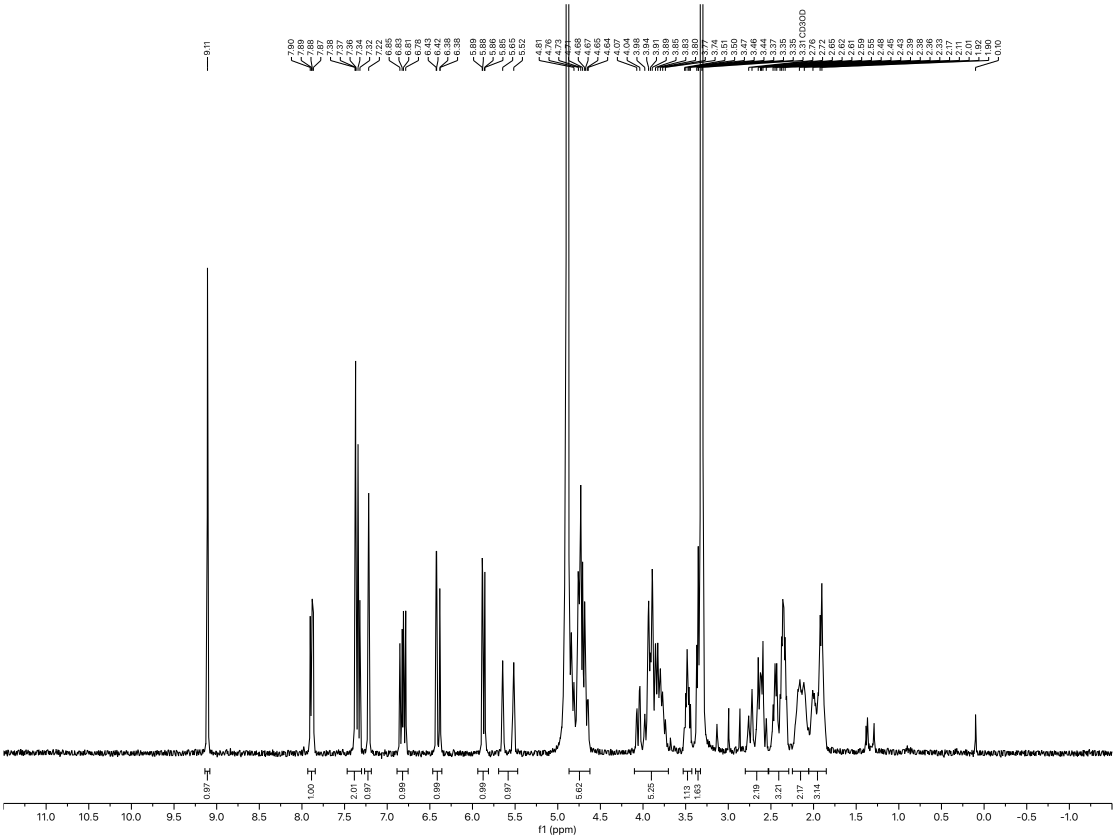

9.11
7.90
7.89
7.88
7.87
7.38
7.37
7.36
7.34
7.32
7.22
6.85
6.83
6.81
6.78
6.43
6.42
6.38
6.38
5.89
5.88
5.86
5.85
5.65
5.52
4.81
4.76
4.73
4.71
4.68
4.67
4.65
4.64
4.07
4.04
3.98
3.94
3.91
3.89
3.85
3.83
3.80
3.77
3.74
3.51
3.50
3.47
3.46
3.44
3.37
3.35
3.35
3.31 CD3OD
2.76
2.72
2.65
2.62
2.61
2.59
2.55
2.48
2.45
2.43
2.39
2.38
2.36
2.33
2.17
2.11
2.01
1.92
1.90
0.10
0.97
1.00
2.01
0.97
0.99
0.99
0.99
0.97
5.62
5.25
1.13
1.63
2.19
3.21
2.17
3.14
11.0
10.5
10.0
9.5
9.0
8.5
8.0
7.5
7.0
6.5
6.0
5.5
5.0
4.5
4.0
3.5
3.0
2.5
2.0
1.5
1.0
0.5
0.0
-0.5
-1.0
f1 (ppm)
